# A split enzyme reporter for fast-acting, sensitive biosensors

**DOI:** 10.64898/2026.12.15.774319

**Authors:** Alexandra T. Patterson, Karly M. Liebendorfer, Mark P. Styczynski

## Abstract

Commonly used reporters for synthetic biology-based biosensors are poorly suited for point-of-care translation due to limited sensitivity, reliance on specialized equipment, or the need for expensive substrates. To overcome these critical limitations, we characterized and re-engineered the most commonly used colorimetric reporter, the *E. coli* β-galactosidase enzyme (LacZ). We first showed that the widely-used split LacZ system places severe constraints on the biosensors in which it is used due to high background activity, poor sensitivity, and slow response time. To mitigate these issues, we rationally designed and screened novel split sites in LacZ that, when used in biosensors, dramatically improve sensor performance. The improved split enzyme can be modularly deployed across a wide variety of biosensors to reduce response time, increase sensitivity, and enable semi-quantification, bringing these systems closer to point-of-care translation.

**Graphical Abstract:** 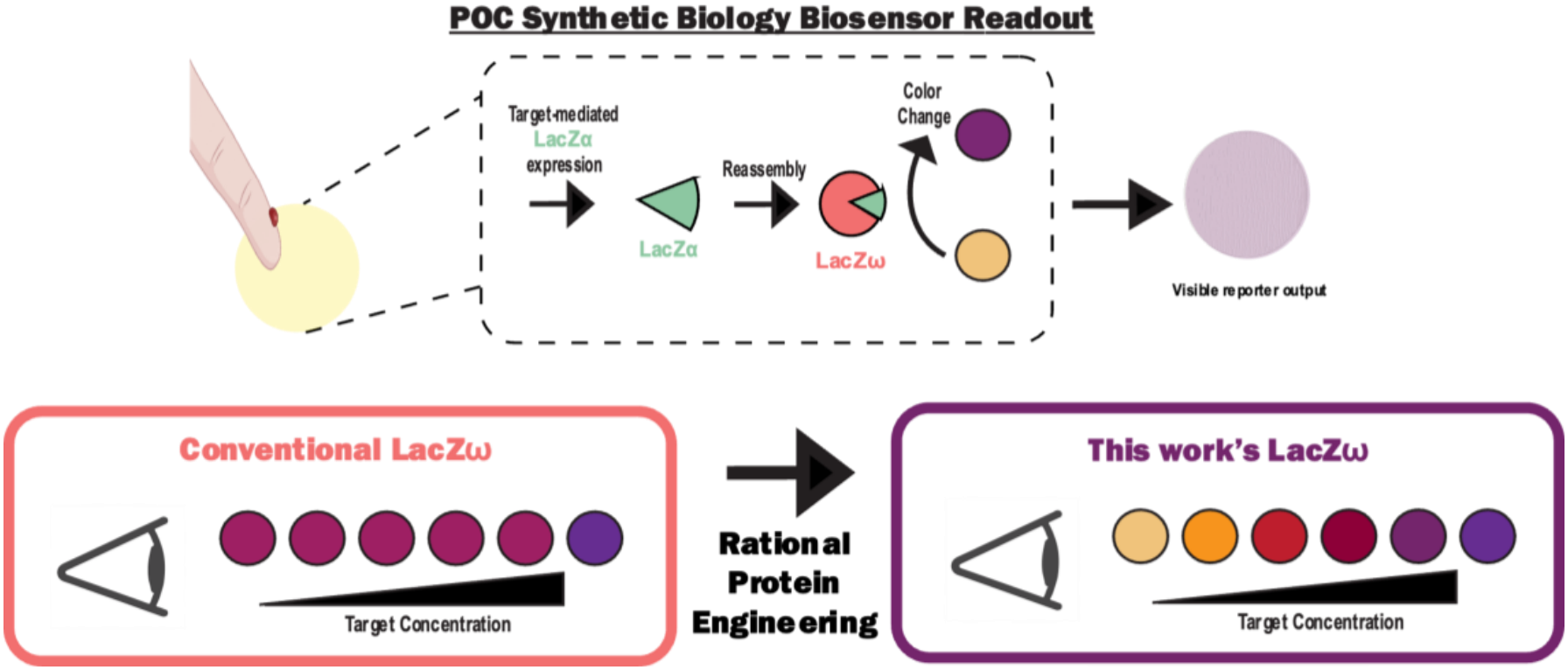

## 1. Introduction

Translation of next-generation biosensors from the lab to the point of care (POC) could enable the rapid, decentralized delivery of diverse diagnostics that would better guide personal and clinical decision-making, improving health outcomes.^1–3^ Synthetic biology platforms, where biomolecular machinery is programmed as genetic “circuits” to execute complex functions, offer a promising alternative to conventional diagnostic approaches and have been successfully used for the modular sensing of proteins,^4–6^ small molecules,^7,8^ and nucleic acids.^9–11^ However, deployment of these platforms for use in the field has generally been hampered by long times for sensor response, complex protocols for end users, or requirements for high-cost equipment, often necessitating a trade-off between sensitivity and field-friendliness.^4,9,11–13^

Improving reporter proteins for synthetic-biology-based sensors could broadly address these challenges, as reporter functionality affects the sensitivity, response time, and equipment requirements for biosensors.^11,14,15^ For POC use, colorimetric reporters are often strongly preferred over fluorescent or luminescent reporters, as they can be visualized without equipment, often do not require expensive substrates, and are easy to use. One of the most widely used colorimetric reporters for synthetic-biology-based biosensors is the *E. coli* enzyme β-galactosidase (LacZ).^16^ LacZ hydrolyzes specific bonds between galactose and other moieties, such that when coupled with galactose-containing colorimetric substrates, it can rapidly produce a visually interpretable color change output.^17,18^

To enable acceleration of that color change, LacZ can be split into two fragments that spontaneously reassemble: LacZα, which is approximately the first sixty amino acids of the enzyme, and LacZω, which is approximately the rest of the enzyme. Each fragment should ideally only exhibit enzymatic activity after complementation with the other.^19,20^ Thus, a full LacZ reporter can be replaced by the α fragment as the reporter, with the ω fragment constitutively present (“pre-expressed”) but ideally not generating output on its own. Upon target sensing, the smaller α fragments are synthesized and recombine with ω fragments to generate a visible color change (Figure 1A).^19–22^ The faster expression of the α fragment (∼6% of the complete LacZ) allows more LacZ formation in a given time compared to expressing the complete enzyme, amplifying the detectable signal.^19^

**Figure 1:**
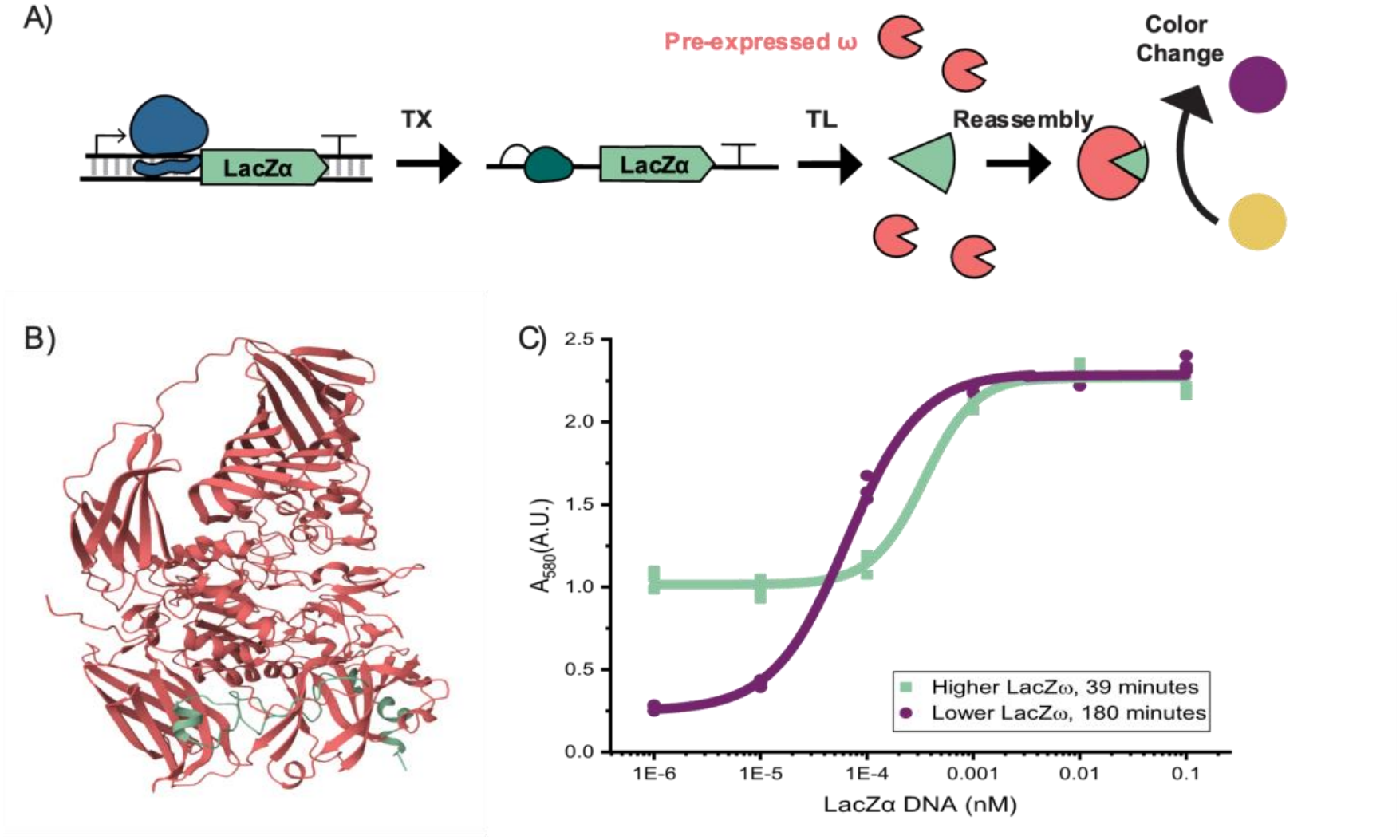
Functionality of the conventional split LacZ system in biosensors. (A) Cartoon of split LacZ reporter strategy. LacZα DNA is transcribed (TX) by RNA polymerase (blue shapes on left) and translated (TL) by ribosomes (dark green shape). LacZα fragments reassemble with constitutively present, pre-expressed LacZω fragments to create the full, functional split LacZ protein that can cleave CPRG to produce a color change from yellow to purple. (B) AlphaFold-predicted structure of the conventional LacZα (green) and LacZω (pink) fragments reassembled as a LacZ monomer. (C) Absorbance readings over a range of LacZα DNA concentrations at two different pre-expressed LacZω concentrations (10% and 0.01% dilution) in a PURE cell-free expression system. Absorbance captures the conversion of yellow CPRG to purple CPR. Data for each LacZω concentration are read at a single time point (39 minutes for high LacZω; 180 minutes for low LacZω) that maximizes the difference between the signal with and without LacZα across all tested LacZα concentrations. Lines represent the fitted Hill 1 equation. Dots represent data for n = 3 technical replicates. See methods for detailed description of all calculations.

We sought to improve split LacZ functionality with the ultimate goal of reducing response time and LOD across a broad range of synthetic-biology-based sensors.^23–26^ Here, we demonstrate that the previously reported, conventional split site for LacZ leads to extremely high levels of non-specific activity from the ω fragment that undermine split LacZ’s potential advantages in sensitivity and time to response. To overcome this limitation, we rationally designed and tested new split sites that exhibit negligible levels of non-specific activity (which we hereafter refer to as “leak”) and faster colorimetric turnover. We then used the best-performing novel split site in diverse biosensing contexts, showing orders of magnitude increases in sensitivity and substantial reductions in time to sensor response.

## 2. Methods

### 2.1 Strains and plasmid preparation

DNA oligonucleotides for cloning and sequencing were synthesized by Eurofins Genomics. Sequences for the protein and RNA sensors were synthesized by Twist Biosciences. Plasmids were cloned by either Gibson assembly^27^ or blunt-ended ligation.^28^ The plasmid pJL1, with a ColE1 origin and kanamycin resistance cassette, was used as the backbone vector for all plasmids. *E. coli* strain DH10β was used for cloning and plasmid preparations. Additional details on DNA preparation are in the Supplementary Methods.

### 2.2 Preparation of crude cellular lysate

Unless otherwise specified, cellular lysate for all experiments was prepared as previously described.^23^ Briefly, BL21 Star (DE3) *ΔlacIZYA* cells were grown in 2x YTP medium at 37°C with induction of T7 RNA polymerase until harvesting in the mid-exponential growth phase. After multiple washes, cells were lysed via sonication and the lysate was clarified and dialyzed. Additional details on lysate preparation are in the Supplementary Methods.

### 2.3 Cell-free reactions

Lysate-based cell-free reactions for all experiments were run as previously described^24^, with energy, transcription, and translational resources and cofactors provided to the reactions. Additional details are provided in the Supplementary Methods. PURE cell-free reactions were run with PURExpress (New England BioLabs); solutions I and II were mixed as directed by the manufacturer. CPRG was added at 0.6 mg/mL. Plasmid and pre-expressed LacZω or LacZ_1-954_ were added at the concentrations specified for each experiment.

### 2.4 Pre-expression of LacZ fragments

LacZω and LacZ_1-954_ were pre-expressed in either PURE or lysate-based cell-free systems such that all PURE reactions used LacZ fragments pre-expressed in PURE and all lysate-based reactions used LacZ fragments pre-expressed using lysate. Pre-expression used the above protocols with a few minor modifications. All pre-expression reactions contained 5 nM of the appropriate LacZ fragment plasmid. After reaction assembly, reactions were incubated in a benchtop incubator at 37°C in 1.5 mL microcentrifuge tubes. After 2 hours, reactions were aliquoted into small volumes to avoid freeze-thaw cycles and were stored at –80°C until use.

Before use, frozen pre-expression reactions were thawed and diluted (if stated) in water. Then, pre-expression reactions were added such that the final reaction volume was comprised of 10%, 1%, 0.1%, or 0.01% pre-expression reaction.

### 2.5 Data processing and analysis

Scalar metrics for comparing output curves (ABC, or Area Between Curves) were calculated as previously described.^4^ In general, the greater the ABC, the better the split LacZ functionality (earlier color change or greater difference in visual sensor color between on and off conditions).

The maximum dynamic range was calculated by summing the fold-change between signal with and without LacZα across all LacZα DNA concentrations at each minute. The the maximum dynamic range was determined using the time point corresponding to the maximum summed fold-change and was used for data visualization in Fig. 1C and Fig. S4.

Reactions were performed in triplicate and uncertainty was propagated as appropriate. Curves were fitted to a modified Hill equation with offset.

Pictures of colorimetric reactions were taken with an iPhone 15. Pictures are of 10 μL reactions in clear, flat-bottomed 384-well plates on top of a white piece of paper. The centers of the wells of interest were cropped using Adobe Illustrator and combined to make color arrays. Contrast was uniformly increased to all photos to make them better resemble their appearance to the naked eye.

Additional details on data processing and analysis are provided in the Supplementary Methods.

### 2.6 Determining split sites using SPELL

The public web server for SPELL was used according to published instructions with PDB LacZ structure 1F4H.^29^

### 2.7 Protein purification

Expression and purification of mCherry used in the protein sensor was performed consistent with previously reported protocols.^30^ Briefly, plasmids expressing 6×His-tagged proteins under pBAD regulation were transformed into BL21 *ΔlacIZYA* cells. After culture and subculture, protein expression was induced and later cells were harvested, washed, and lysed via sonication. Supernatants were clarified and initially purified on a Ni-NTA column followed by size exclusion chromatography, with the resulting protein buffer-exchanged into S30B buffer for purity and concentration determination before storage. Additional details are provided in the Supplementary Methods.

### 2.8 Protein sensing reactions

Briefly, T7-CGG polymerase fragments fused to Lam4 and Lam2 (nanobodies for mCherry)^31^ were pre-expressed individually in a PURE system at 5 nM. Reactions were incubated in a benchtop incubator at 37°C in 1.5 mL microcentrifuge tubes. After 2 hrs, reactions were aliquoted into small volumes to avoid freeze-thaw cycles and were stored at –80°C until use.

Before use, polymerase fragments were thawed and added to the final sensing reaction at a concentration of 0.07 μL pre-expressed polymerase fragment/10 μL cell-free reaction. The sensing reaction also consisted of manufacturer-specified PURE reagents, a reporter plasmid at 5 nM, CPRG at 0.6 mg/mL, and PEG to 2% of the final volume. 1% v/v LacZ_1-954_ (purple bars) was added or 0.1% v/v of the conventional split LacZω variant (green bars) was added. These levels were chosen to ensure that split LacZ leak remains negligible for the entirety of a one-hour incubation. Purified mCherry was added at the specified concentrations, and an equal volume of S30B buffer (i.e., protein storage buffer) was used as a negative control (labelled as the 0 nM condition).

### 2.9 Preparation of trigger RNA

A trigger RNA serving as a model nucleic acid target was transcribed from a linear DNA template using HiScribe T7 High Yield RNA Synthetics kit according to the manufacturer’s protocol (New England Biolabs). Following RNA synthesis, DNase I (Zymo Research) was added to degrade the linear DNA template. The RNA products were then purified using an RNA Clean and Concentrator kit (Zymo Research) according to the manufacturer’s protocol. Following purification, RNA concentration was measured on a Nanodrop 2000, sub-aliquoted to reduce freeze-thaw cycles, and stored at −80 °C.

### 2.10 Toehold switch reactions

RNA sensing reactions were performed as previously described.^32^ Briefly, the sensing reaction consisted of manufacturer-specified PURE reagents, the switch plasmid at 0.01 nM, CPRG at 0.6 mg/mL, and PEG to 2% of the final volume. 1% v/v LacZ_1-954_ or 0.1% v/v of the conventional split LacZω variant was added. These levels were selected to ensure that split LacZ leak remains negligible for the entirety of a one-hour incubation. Purified RNA was added at the specified concentrations.

### 2.11 Absorbance measurements

Reactions were run in 10 μL volumes in 384-well small volume plates (Greiner Bio-One), and a clear adhesive film was used to cover the plate and prevent evaporation. Plates were incubated in a BioTek Synergy H4 plate reader at 37°C with absorbance measurements at 580 nm taken every minute.

## 3. Results and Discussion

We used cell-free systems for rapid screening and characterization of the conventional and novel split LacZ systems. Cell-free systems are *in vitro* mixtures of transcriptional and translational machinery that enable gene expression outside of cells via the addition of exogenous DNA. These systems are widely used as chasses for biosensors, priming our findings for future translation.^33–37^ We tested the LacZ systems using both a Protein expression Using Recombinant Elements (PURE) system and a crude cell lysate cell-free system.

We began by constitutively expressing the commonly used LacZ variant αΔ60-1023 in the presence of varying amounts of pre-expressed ωΔ6-41 (i.e., ω was expressed in a separate cell-free reaction prior to the addition of LacZα DNA) (Figure 1A,B).^19,22^ For simplicity, we refer to this variant as the conventional split LacZ system. We analyzed the activity of the conventional split LacZ using the colorimetric substrate CPRG, which when cleaved produces a visible color change from yellow to purple that can be quantified via absorbance at 580 nm. The ability to detect low levels of DNA coding for constitutively expressed LacZα can be considered as analogous to the ability to detect low levels of target in a biosensor: the presence of a small amount of target would induce expression of a small amount of LacZα, such that the critical level of LacZα DNA needed for detectable signal in this simple model is similar to the minimum amount of biosensor target needed to induce detectable expression of LacZα.

While it is widely assumed that the conventional LacZω fragment has little to no catalytic activity without LacZα^17^, we showed that this is not true. Adding only pre-expressed ω fragments to either a PURE or a lysate-based cell free expression system (Figure S1A and Figure S2A, dark green symbols), we observed high levels of leak. To further characterize this phenomenon, we titrated varying amounts of ω fragment pre-expression reactions (Figure S1B-D, Figure S2B-D, dark green symbols) and observed a tradeoff between decreased leak with lower amounts of LacZω and increased time to colorimetric saturation in the presence of LacZα DNA (Figure S1 and Figure S2, light green symbols). Furthermore, other previously published split LacZ variants M15 (ω_Δ11-41_) and M112 (ω_Δ23-31_) showed similarly high levels of leak, reflecting the pervasive nature of this phenotype^38,39^ (Figure S3 and Figure S4).

To approximate the effects of LacZω leak on biosensor functionality, we titrated different concentrations of DNA constitutively expressing LacZα and compared the rate of color change with either a high or low (lowest that still saturated signal after three hours) concentration of pre-expressed LacZω. Higher levels of LacZω again yielded a faster reaction and higher levels of leak. Critically, this led to a marked decrease in sensitivity (i.e., required more LacZα DNA to achieve a discernibly different OD_580_): ∼10-fold for both PURE (Figure 1C, Figure S5) and lysate-based reactions (Figure S6). In addition to sensitivity challenges, high levels of leak substantially reduced sensor robustness. The dynamic range—here seen as the difference in color change with and without LacZα DNA—was approximately halved at the higher LacZω concentration, making visual discrimination more difficult. Furthermore, elevated LacZω leak at higher LacZω concentrations shortened the time window before a saturated terminal absorbance was reached, which would require precise timing in a sensing assay to avoid all conditions becoming saturated and thus visually indistinguishable (Figure S5A, Figure S7A). In total, these results suggest clear tradeoffs between time to sensor response, sensitivity, and robustness, motivating our efforts to engineer new split LacZ reporters.

We hypothesized that splitting LacZ differently might address this problem by minimizing leak from the fragments. The full LacZ protein consists of an α-peptide chain (where all split sites tested thus far have been located) and four domain regions, the last of which is the β-galactosidase small chain.^40^ Previous mutagenesis studies have identified the β-galactosidase small chain to have a high proportion of amino acids critical for enzyme function, making it a promising target for a new split site.^40^ To identify potential cut sites within this region we used the Split Proteins rEassembly by Ligand or Light (SPELL) server, which scores and recommends optimal split sites based on thermodynamic (i.e., “split energy”) and physical characteristics (i.e., the solvent accessible area) using a 3D structure of the intact protein.^29^ We down-selected recommended cut sites by focusing on those that generated one large fragment (>80% of total LacZ) and one small fragment (<20% of total LacZ), consistent with our goal to accelerate and amplify sensor response. To further increase the likelihood of success, we tested all newly identified variants with in-frame SYNZIPs, leucine zippers that should improve colocalization affinity for the two fragments^41^. We assessed sensor performance using a recently reported metric that captures both the magnitude and speed of colorimetric differences between on and off states (area between curves, or ABC).^4^

We found that split sites at amino acids 848 (Figure 2A, blue symbols) and 954 (Figure 2A, green symbols) increased functionality compared to the conventional split system (Figure 2A, black symbols). Unexpectedly, this improvement was attributable not only to negligible leak, but also to faster color change upon complementation (Figure S8A-B and Figure S9A-B). We also note that while adding SYNZIPs to the conventional split system did slightly improve performance, including a slight reduction in leak perhaps due to steric hindrance to LacZ tetramer reassembly (Figure S3 and Figure S4), their presence was insufficient to lead to the substantial performance improvements found for the new split sites (Figure S8 and Figure S9).

**Figure 2.**
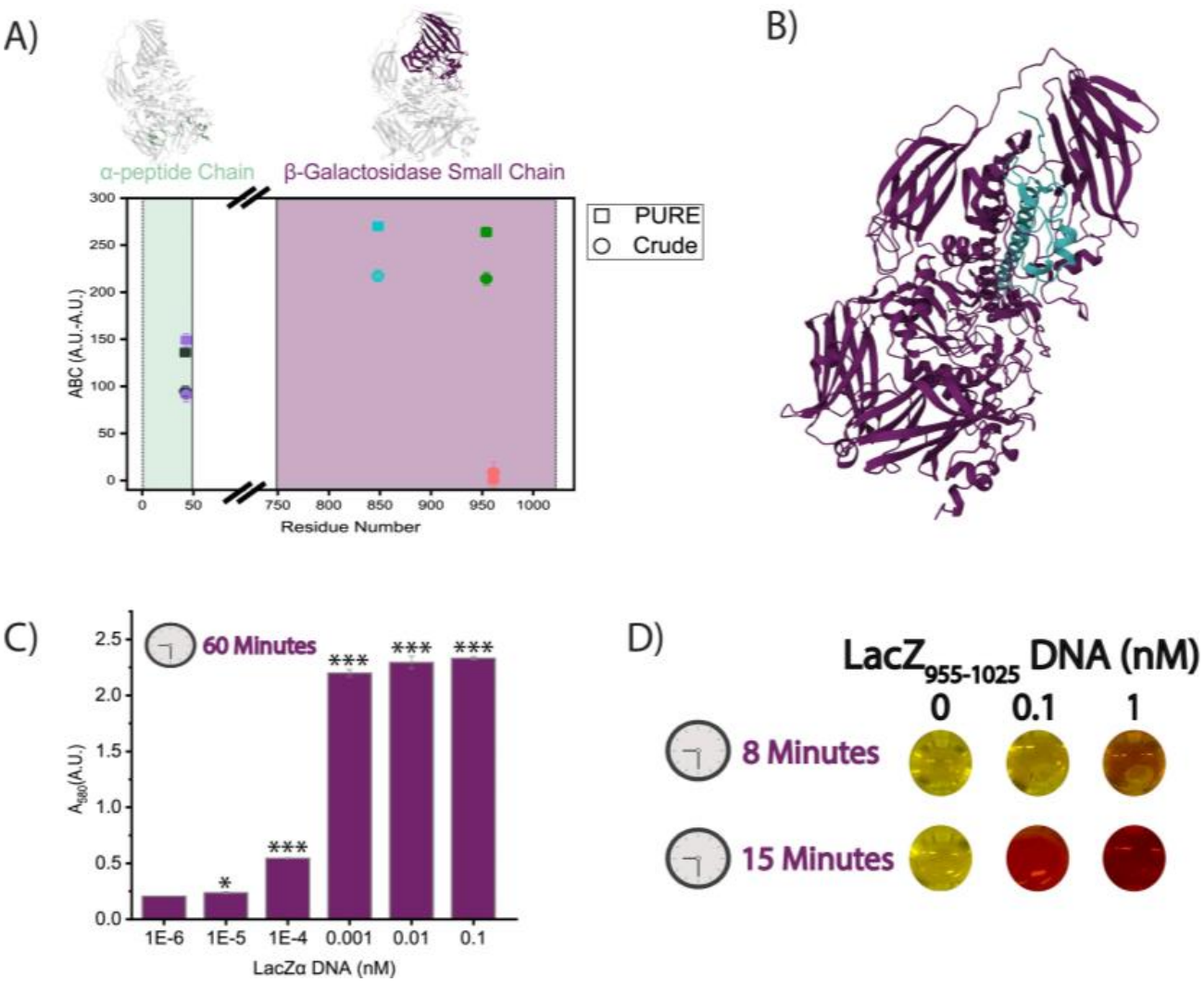
Development and characterization of a novel split LacZ system. (A) Different colored data points represent unique split sites in the LacZ protein, where the residue number is the final residue in the N-terminal fragment. ABC values characterize both the leak and activation of a given split site (see methods). Squares indicate the ABC in a PURE system, while circles indicate the ABC in a lysate-based system. For the PURE system, LacZω DNA was added at 0.25 nM (*i*.*e*., LacZω was not pre-expressed) and LacZα DNA was added at 0.1 nM for all variants. For the lysate-based system, LacZω DNA was added at 0.5 nM and LacZα DNA was added at 0.1 nM for all variants. Regions of the protein sequence comprising the α-peptide chain and the β-galactosidase small chain are indicated by shading, with representative structures highlighting these regions in the full protein displayed above the figure (generated using AlphaFold). (B) AlphaFold-predicted structure of the top performing LacZ_1-954_ (purple) and LacZ_955-1025_ (blue) variant. (C) Absorbance readings after 60 minutes for a range of LacZ_955-1025_ DNA concentrations after a one-hour incubation using the AA954 split LacZ variant in a PURE system with LacZ_1-954_ pre-expressed and added at 1%. Statistical significance was calculated to determine if the tested LacZ_955-1025_ concentrations tested yielded different signals from the lowest concentration tested (10^-6^ nM). Statistical significance was analyzed using a two-sample two-tail t-test (from left to right: p = 0.025, 5.05E-5, 1.48E-4, 3.73E-4, 2.92E-5; *=<0.05, ***=<0.0001) (D) Representative images of two different LacZ_955-1025_ DNA concentrations after either an 8- or 15-minute incubation using the AA954 split LacZ variant in a PURE system with LacZ_1-954_ pre-expressed and added at 10%. Bars and data points represent the arithmetic mean ± SD of n = 3 technical replicates.

We chose to focus further characterization efforts on split site AA954 (despite its slightly higher leak than AA848) because it had high activity and the small size of the LacZ_955-1025_ fragment should facilitate rapid fragment production in a sensor (Figure 2B). We compared leak at different titrations of pre-expressed LacZ_1-954_. and found no measurable leak even at “high” (i.e., 10%) concentrations (Figure S10). This low level of leak allows it to be used at high enough concentrations that it can achieve the same sensitivity and dynamic range as the conventional split site in a third of the time, overcoming the tradeoff between sensor response time, sensitivity, and visual interpretability (Figure 2C vs. Figure 1C). Furthermore, we found that thanks to their rapid reassembly, these new fragments allowed visual detection in as little as 8 minutes and visually distinct semi-quantification across an order of magnitude in just 15 minutes (Figure 2D). This time to visual response would make sensors using these reporters competitive with LFAs, greatly aiding in future translational possibilities.^42^

We do note that in some cases, adding 10% LacZ_1-954_ did reduce sensitivity due to an artifact of our pre-expression protocol (*i*.*e*., some LacZ_1-954_ DNA is carried through from the pre-expression into the final sensing reaction, which can pull transcriptional and translational resources away from the lower levels of LacZ_955-1025_ DNA and thus reduce sensitivity (data not shown)).^43^ Therefore, for further experiments we chose to add larger LacZ fragments at levels that also did not produce resource competition.

As a final proof of concept, we integrated this new split site into two previously established sensing platforms. We compared detection efficiency after a 25-minute incubation using either LacZ_1-954_ /LacZ_955-1025_ or the conventional split LacZ variant. In implementing these sensing assays, we pre-expressed and added the larger fragment (either LacZ_1–954_ or LacZω) at their highest respective concentrations that did not produce a color change due to leak within 1 hour and did not result in resource competition (1% and 0.1%, respectively), mimicking the operational constraints of POC biosensors.

To demonstrate protein sensing, we employed a recently reported split RNA polymerase platform for detection of mCherry.^4^ The AA954 split system achieved a visually distinct dynamic range across a broad range of protein concentrations in under 25 minutes (Figure 3A-B, purple bars). The conventional split system did not have any detectable signal at this timepoint, taking close to 40 minutes to respond at the highest protein concentrations (Figure S11A, green bars).

**Figure 3.**
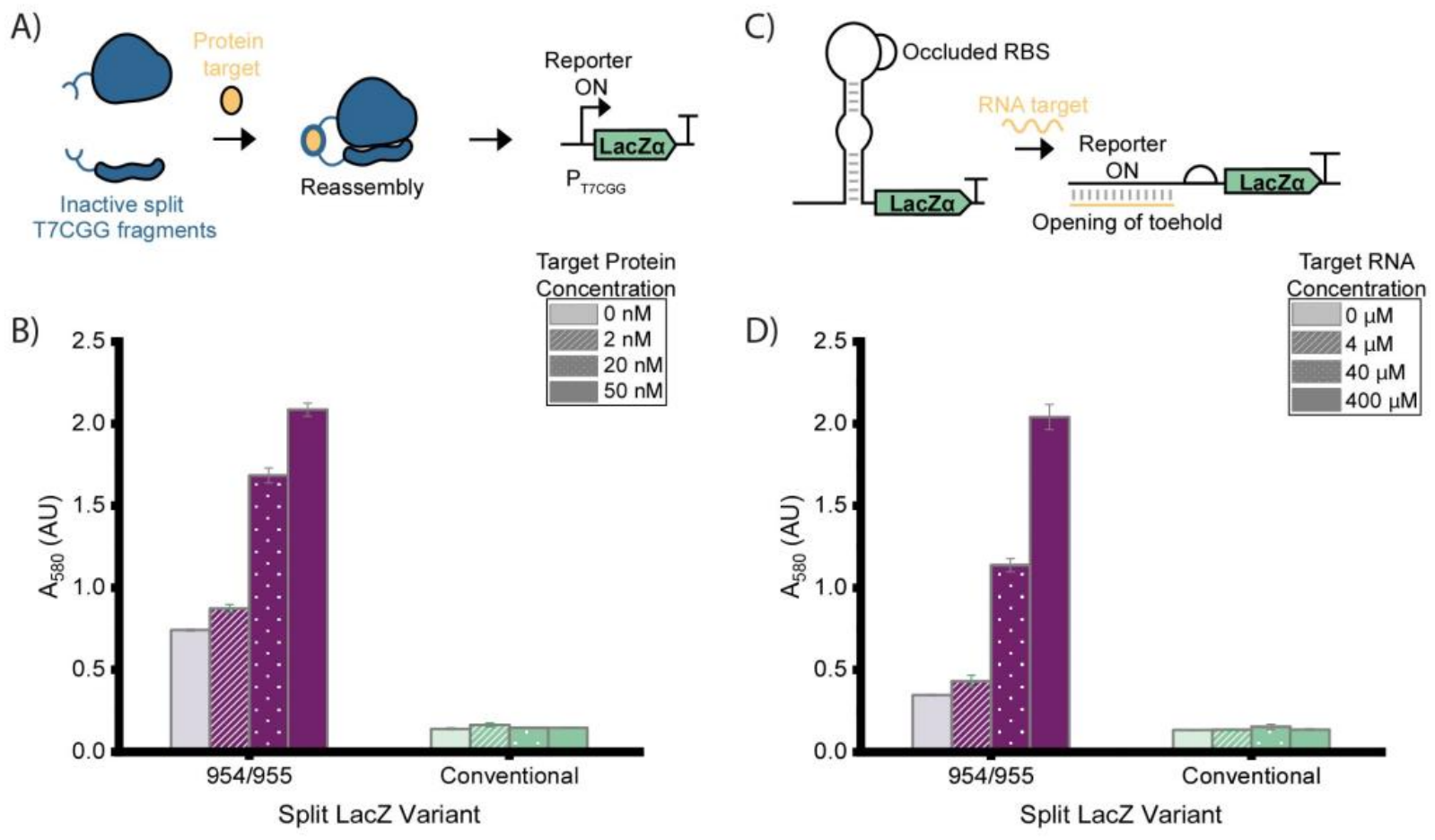
Split LacZ variant performance in two common biosensor designs. (A) Schematic of protein sensing mechanism. A split T7 RNA polymerase variant reassembles upon addition of a target protein. After reassembling, it transcribes and allows translation of either LacZ_955-1025_ or LacZα. (B) Absorbance readings for a range of target protein concentrations after a 25-minute incubation for the AA954 and conventional split LacZ variants. (C) Schematic of RNA sensing mechanism. An RNA toehold switch unfolds upon addition of a target RNA, allowing the ribosome to access the ribosomal binding site and initiate translation of either LacZ_955-1025_ or LacZα. (D) Absorbance readings for a range of target RNA concentrations after a 25-minute incubation for the AA954 and conventional split LacZ variants. For all figures in this panel, we added either LacZ_1-954_ (purple bars) at 1% or the conventional split LacZ variant (green bars) at 0.1%, maximizing signal output while ensuring that LacZ leak remains negligible for the entirety of the reaction. All experiments were performed in a PURE system. Bars and error bars represent the arithmetic mean ± SD of *n* = 3 technical replicates.

To demonstrate nucleic acid sensing, we employed a toehold switch for detection of a model nucleic acid designed to target Bacteroides thetaiotaomicron.^32^ The new split LacZ variant yielded a visually distinguishable range of colors across three orders of magnitude of target RNA after only a 25-minute incubation (Figure 3C-D, purple bars). As in the protein sensor, the conventional split LacZ system had no output at this time and took close to 40 minutes to show any detectable signal (Figure S11B, green bars).

## 4. Conclusions

In conclusion, we have re-engineered the previously-reported and widely-used split LacZ reporter for colorimetric, equipment-free semi-quantification of biomarkers at the POC. Before this work, the split LacZ design consistently used in synthetic biology-based sensors had remained mostly untouched since its original publication in 1975. We showed that the improved split LacZ variants designed here are far superior to the conventional system, enabling rapid and sensitive biomarker detection in diverse biosensor contexts. Although we have focused on the use of split LacZ in cell-free environments, this variant is expected to have utility in both *in vitro* purified and *in vivo* whole cell environments as well, as the variant appears to be robust to changes in physical and chemical environment (for example, between PURE and lysate-based systems). This work yields a broadly deployable novel reporter that can be rapidly and easily integrated into diverse synthetic biology–based biosensors, significantly advancing POC translatability.

## Supporting Information

Methods, Supplementary Figures S1: Characterization of leak and activation of the conventional Split LacZ system in a purified lysate. S2: Characterization of leak and activation of the conventional Split LacZ system in a crude lysate. S3: Time course data comparing activation and leak of conventional split LacZ variants in a purified lysate. S4: Time course data comparing activation and leak of conventional split LacZ variants in a crude lysate. S5: Raw data for Figure 1C. S6: Output at maximum dynamic range achieved for the conventional split LacZ in a crude lysate. S7: Raw data for Figure S6. S8: Raw data for Figure 2B. S9: Raw data for Figure 2B. S10: Analysis of leak at different concentrations of pre-expressed LacZ_1-954_ in a purified lysate. S11: Biomarker detection after longer incubation corresponding to Fig3A/B. Table S1: Amino acid sequences for all LacZ fragments used in this study.

## Author Contributions

Conceptualization: ATP and MPS; Data curation: ATP and KML; Formal Analysis: ATP and KML; Writing – Original Draft: ATP; Writing – Review & Editing: ATP, KML, and MPS; Visualization: ATP and KML; Supervision: MPS; Funding Acquisition: MPS.

## Acknowledgments

We thank Megan A. McSweeney and Kathryn Loeffler for purification of the mCherry protein.

## Abbreviations

POC: point-of-care
LFA: lateral flow assay
PURE: Purified Recombinant Elements
LacZ: β-Galactosidase

## REFERENCES

(1) Fleming, K. A.; Horton, S.; Wilson, M. L.; Atun, R.; DeStigter, K.; Flanigan, J.; Sayed, S.; Adam, P.; Aguilar, B.; Andronikou, S.; Boehme, C.; Cherniak, W.; Cheung, A. N.; Dahn, B.; Donoso-Bach, L.; Douglas, T.; Garcia, P.; Hussain, S.; Iyer, H. S.; Kohli, M.; Labrique, A. B.; Looi, L.-M.; Meara, J. G.; Nkengasong, J.; Pai, M.; Pool, K.-L.; Ramaiya, K.; Schroeder, L.; Shah, D.; Sullivan, R.; Tan, B.-S.; Walia, K. The Lancet Commission on Diagnostics: Transforming Access to Diagnostics. *Lancet (London*, England) 2021, 398 (10315), 1997. 10.1016/S0140-6736(21)00673-5

(2) Mabey, D.; Peeling, R. W.; Ustianowski, A.; Perkins, M. D. Diagnostics for the Developing World. Nat Rev Microbiol 2004, 2 (3), 231–240. 10.1038/nrmicro841

(3) Land, K. J.; Boeras, D. I.; Chen, X.-S.; Ramsay, A. R.; Peeling, R. W. REASSURED Diagnostics to Inform Disease Control Strategies, Strengthen Health Systems and Improve Patient Outcomes. Nat Microbiol 2019, 4 (1), 46–54. 10.1038/s41564-018-0295-3

(4) A modular cell-free protein biosensor platform using split T7 RNA polymerase | Science Advances. https://www.science.org/doi/10.1126/sciadv.ado6280 (accessed 2025-05-06)

(5) Capin, J.; Mayonove, P.; DeVisch, A.; Becher, A.; Ngo, G.; Courbet, A.; Ragotte, R. J.; Gonsaud, M. C.; Espeut, J.; Bonnet, J. CF2H: A Cell-Free Two-Hybrid Platform for Rapid Protein Binder Screening. bioRxiv July 16, 2025, p 2025.07.16.665152. 10.1101/2025.07.16.665152

(6) Lee, P.-W.; Mottaghi, S. S.; Lugnier, M. G.; Maerkl, S. J. A T7 RNAP Regulatory Toolbox for Cell-Free Network Engineering and Biosensing Applications. bioRxiv June 18, 2025, p 2025.06.18.660355. 10.1101/2025.06.18.660355

(7) Jung, J. K.; Alam, K. K.; Verosloff, M. S.; Capdevila, D. A.; Desmau, M.; Clauer, P. R.; Lee, J. W.; Nguyen, P. Q.; Pastén, P. A.; Matiasek, S. J.; Gaillard, J.-F.; Giedroc, D. P.; Collins, J. J.; Lucks, J. B. Cell-Free Biosensors for Rapid Detection of Water Contaminants. Nat Biotechnol 2020, 38 (12), 1451–1459. 10.1038/s41587-020-0571-7

(8) Soudier, P.; Zúñiga, A.; Duigou, T.; Voyvodic, P. L.; Bazi-Kabbaj, K.; Kushwaha, M.; Vendrell, J. A.; Solassol, J.; Bonnet, J.; Faulon, J.-L. PeroxiHUB: A Modular Cell-Free Biosensing Platform Using H2O2 as Signal Integrator. ACS Synth. Biol. 2022, 11 (8), 2578–2588. 10.1021/acssynbio.2c00138

(9) Green, A. A.; Silver, P. A.; Collins, J. J.; Yin, P. Toehold Switches: De-Novo-Designed Regulators of Gene Expression. Cell 2014, 159 (4), 925–939. 10.1016/j.cell.2014.10.002

(10) McSweeney, M. A.; Zhang, Y.; Styczynski, M. P. Short Activators and Repressors of RNA Toehold Switches. ACS Synth. Biol. 2023, 12 (3), 681–688. 10.1021/acssynbio.2c00641

(11) Phillips, E. A.; Silverman, A. D.; Joneja, A.; Liu, M.; Brown, C.; Carlson, P.; Coticchia, C.; Shytle, K.; Larsen, A.; Goyal, N.; Cai, V.; Huang, J.; Hickey, J. E.; Ryan, E.; Acheampong, J.; Ramesh, P.; Collins, J. J.; Blake, W. J. Detection of Viral RNAs at Ambient Temperature via Reporter Proteins Produced through the Target-Splinted Ligation of DNA Probes. *Nat*. Biomed. Eng 2023, 1–12. 10.1038/s41551-023-01028-y

(12) Liu, G. Grand Challenges in Biosensors and Biomolecular Electronics. Front Bioeng Biotechnol 2021, 9, 707615. 10.3389/fbioe.2021.707615

(13) Biosensors: Developments, Challenges and Perspectives; Mathew, R., Ajayan, J., Eds.; Springer Tracts in Electrical and Electronics Engineering; Springer Nature: Singapore, 2024. 10.1007/978-981-97-3048-3

(14) Copeland, C. E.; Heitmeier, C. J.; Doan, K. D.; Lee, S. C.; Porche, K. B.; Kwon, Y.-C. Expanding the Cell-Free Reporter Protein Toolbox by Employing a Split mNeonGreen System to Reduce Protein Synthesis Workload. ACS Synth Biol 2024, 13 (6), 1663–1668. 10.1021/acssynbio.3c00752

(15) Lopreside, A.; Wan, X.; Michelini, E.; Roda, A.; Wang, B. Comprehensive Profiling of Diverse Genetic Reporters with Application to Whole-Cell and Cell-Free Biosensors. Anal. Chem. 2019, 91 (23), 15284–15292. 10.1021/acs.analchem.9b04444

(16) Sharpes, C. E.; McManus, J. B.; Blum, S. M.; Mgboji, G. E.; Lux, M. W. Assessment of Colorimetric Reporter Enzymes in the PURE System. ACS Synth. Biol. 2021, 10 (11), 3205–3208. 10.1021/acssynbio.1c00360

(17) Juers, D. H.; Matthews, B. W.; Huber, R. E. LacZ β-Galactosidase: Structure and Function of an Enzyme of Historical and Molecular Biological Importance. Protein Sci 2012, 21 (12), 1792–1807. 10.1002/pro.2165

(18) McNerney, M. P.; Zhang, Y.; Steppe, P.; Silverman, A. D.; Jewett, M. C.; Styczynski, M. P. Point-of-Care Biomarker Quantification Enabled by Sample-Specific Calibration. Science Advances 2019, 5 (9), eaax4473. 10.1126/sciadv.aax4473

(19) Ma, D.; Shen, L.; Wu, K.; Diehnelt, C. W.; Green, A. A. Low-Cost Detection of Norovirus Using Paper-Based Cell-Free Systems and Synbody-Based Viral Enrichment. Synthetic Biology 2018, 3 (1), ysy018. 10.1093/synbio/ysy018

(20) Guo, Y.; Hui, C.-Y.; Liu, L.; Zheng, H.-Q.; Wu, H.-M. Improved Monitoring of Low-Level Transcription in Escherichia Coli by a β-Galactosidase α-Complementation System. Front Microbiol 2019, 10, 1454. 10.3389/fmicb.2019.01454

(21) Hui, C.; Guo, Y.; Liu, L.; Zheng, H.; Gao, C.; Zhang, W. Construction of a RFP-lacZα Bicistronic Reporter System and Its Application in Lead Biosensing. PLoS ONE 2020, 15 (1), e0228456. 10.1371/journal.pone.0228456

(22) Kim, D.; Kim, J.; Han, J.; Shin, J.; Park, K. S. Split T7 Switch-Mediated Cell-Free Protein Synthesis System for Detecting Target Nucleic Acids. Biosensors and Bioelectronics 2024, 261, 116517. 10.1016/j.bios.2024.116517

(23) Sena-Torralba, A.; Álvarez-Diduk, R.; Parolo, C.; Piper, A.; Merkoçi, A. Toward Next Generation Lateral Flow Assays: Integration of Nanomaterials. Chem. Rev. 2022, 122 (18), 14881–14910. 10.1021/acs.chemrev.1c01012

(24) Gupta, R.; Gupta, P.; Wang, S.; Melnykov, A.; Jiang, Q.; Seth, A.; Wang, Z.; Morrissey, J. J.; George, I.; Gandra, S.; Sinha, P.; Storch, G. A.; Parikh, B. A.; Genin, G. M.; Singamaneni, S. Ultrasensitive Lateral-Flow Assays via Plasmonically Active Antibody-Conjugated Fluorescent Nanoparticles. *Nat*. Biomed. Eng 2023, 7 (12), 1556–1570. 10.1038/s41551-022-01001-1

(25) Liu, Y.; Zhan, L.; Qin, Z.; Sackrison, J.; Bischof, J. C. Ultrasensitive and Highly Specific Lateral Flow Assays for Point-of-Care Diagnosis. ACS Nano 2021, 15 (3), 3593–3611. 10.1021/acsnano.0c10035

(26) Kumar Dey, M.; Iftesum, M.; Devireddy, R.; Ranjan Gartia, M. New Technologies and Reagents in Lateral Flow Assay (LFA) Designs for Enhancing Accuracy and Sensitivity. Analytical Methods 2023, 15 (35), 4351–4376. 10.1039/D3AY00844D

(27) Gibson, D. G.; Young, L.; Chuang, R.-Y.; Venter, J. C.; Hutchison, C. A.; Smith, H. O. Enzymatic Assembly of DNA Molecules up to Several Hundred Kilobases. Nat Methods 2009, 6 (5), 343–345. 10.1038/nmeth.1318

(28) Bhat, G. J.; Lodes, M. J.; Myler, P. J.; Stuart, K. D. A Simple Method for Cloning Blunt Ended DNA Fragments. Nucleic Acids Res 1991, 19 (2), 398. 10.1093/nar/19.2.398

(29) Dagliyan, O.; Krokhotin, A.; Ozkan-Dagliyan, I.; Deiters, A.; Der, C. J.; Hahn, K. M.; Dokholyan, N. V. Computational Design of Chemogenetic and Optogenetic Split Proteins. Nat Commun 2018, 9 (1), 4042. 10.1038/s41467-018-06531-4

(30) McSweeney, M. A.; Patterson, A. T.; Loeffler, K.; de Larrea, R. C. L.; McNerney, M. P.; Kane, R. S.; Styczynski, M. P. A Modular Cell-Free Protein Biosensor Platform Using Split T7 RNA Polymerase. bioRxiv: The Preprint Server for Biology July 19, 2024. 10.1101/2024.07.19.604303

(31) Fridy, P. C.; Li, Y.; Keegan, S.; Thompson, M. K.; Nudelman, I.; Scheid, J. F.; Oeffinger, M.; Nussenzweig, M. C.; Fenyö, D.; Chait, B. T.; Rout, M. P. A Robust Pipeline for Rapid Production of Versatile Nanobody Repertoires. Nat Methods 2014, 11 (12), 1253–1260. 10.1038/nmeth.3170

(32) Takahashi, M. K.; Tan, X.; Dy, A. J.; Braff, D.; Akana, R. T.; Furuta, Y.; Donghia, N.; Ananthakrishnan, A.; Collins, J. J. A Low-Cost Paper-Based Synthetic Biology Platform for Analyzing Gut Microbiota and Host Biomarkers. Nat Commun 2018, 9 (1), 3347. 10.1038/s41467-018-05864-4

(33) Wang, B. M.; Chiang, N.; Ekas, H. M.; Brown, D. M.; Dildine, G.; Lucci, T. J.; Feng, S.; Bly, V.; Gaillard, J.-F.; Lucks, J. B.; Karim, A. S.; Shukla, D.; Jewett, M. C. Active Learning-Guided Optimization of Cell-Free Biosensors for Lead Testing in Drinking Water. bioRxiv August 22, 2025, p 2025.08.20.671382. 10.1101/2025.08.20.671382

(34) Arce, A.; Guzman Chavez, F.; Gandini, C.; Puig, J.; Matute, T.; Haseloff, J.; Dalchau, N.; Molloy, J.; Pardee, K.; Federici, F. Decentralizing Cell-Free RNA Sensing With the Use of Low-Cost Cell Extracts. Front Bioeng Biotechnol 2021, 9, 727584. 10.3389/fbioe.2021.727584

(35) Silverman, A. D.; Karim, A. S.; Jewett, M. C. Cell-Free Gene Expression: An Expanded Repertoire of Applications. Nat Rev Genet 2020, 21 (3), 151–170. 10.1038/s41576-019-0186-3

(36) Gräwe, A.; Dreyer, A.; Vornholt, T.; Barteczko, U.; Buchholz, L.; Drews, G.; Ho, U. L.; Jackowski, M. E.; Kracht, M.; Lüders, J.; Bleckwehl, T.; Rositzka, L.; Ruwe, M.; Wittchen, M.; Lutter, P.; Müller, K.; Kalinowski, J. A Paper-Based, Cell-Free Biosensor System for the Detection of Heavy Metals and Date Rape Drugs. PLoS ONE 2019, 14 (3), e0210940. 10.1371/journal.pone.0210940

(37) Piorino, F.; Johnson, S.; Styczynski, M. P. A Cell-Free Biosensor for Assessment of Hyperhomocysteinemia. ACS Synth. Biol. 2023, 12 (8), 2487–2492. 10.1021/acssynbio.3c00103

(38) Welply, J. K.; Fowler, A. V.; Zabin, I. Beta-Galactosidase Alpha-Complementation. Overlapping Sequences. Journal of Biological Chemistry 1981, 256 (13), 6804–6810. 10.1016/S0021-9258(19)69063-0

(39) Matthews, B. W. The Structure of *E. Coli* β-Galactosidase. Comptes Rendus Biologies 2005, 328 (6), 549–556. 10.1016/j.crvi.2005.03.006

(40) Beal, M. A.; Meier, M. J.; Dykes, A.; Yauk, C. L.; Lambert, I. B.; Marchetti, F. The Functional Mutational Landscape of the lacZ Gene. iScience 2023, 26 (12), 108407. 10.1016/j.isci.2023.108407

(41) Thompson, K. E.; Bashor, C. J.; Lim, W. A.; Keating, A. E. SYNZIP Protein Interaction Toolbox: In Vitro and in Vivo Specifications of Heterospecific Coiled-Coil Interaction Domains. ACS Synth. Biol. 2012, 1 (4), 118–129. 10.1021/sb200015u

(42) Biby, A.; Wang, X.; Liu, X.; Roberson, O.; Henry, A.; Xia, X. Rapid Testing for Coronavirus Disease 2019 (COVID-19). Mrs Communications 2022, 12 (1), 12. 10.1557/s43579-021-00146-5

(43) Piorino, F.; Patterson, A. T.; Han, Y.; Styczynski, M. P. Plasmid Crosstalk in Cell-Free Expression Systems. ACS Synthetic Biology 2023, 12 (10), 2843. 10.1021/acssynbio.3c00412

