## Supplemental Files and Methods for "A split enzyme reporter for fast-acting, sensitive biosensors"

### SUPPLEMENTARY INFORMATION

###### **Supplementary Methods**

*Plasmid preparation*

Isolated colonies were grown overnight in LB medium with kanamycin sulfate (33 μg/ml). Plasmid DNA from overnight cultures was purified using EZNA mini prep columns (OMEGA Bio-Tek). Plasmid sequences were verified with Sanger DNA sequencing (Eurofins Genomics) or whole plasmid sequencing (Plasmidsaurus). Sequence-confirmed plasmids were then purified using EZNA midiprep columns (OMEGA Bio-Tek), followed by isopropanol and ethanol precipitation. The purified DNA pellet was reconstituted in elution buffer, measured on a NanoDrop 2000 for concentration, and stored at −20°C until use.

*Lysate preparation*

BL21 Star (DE3) *∆lacIZYA* cells were grown in 2x YTP medium at 37°C and 180 rpm to an OD of 1.7, which corresponded with the mid-exponential growth phase.  Expression of T7 RNA polymerase was induced with 0.4 mM isopropyl β-d-1-thiogalactopyranoside (IPTG) around OD 0.6. Cells were then centrifuged at 2700 rcf and washed three times with S30A buffer, which contains 50 mM tris, 14 mM magnesium glutamate, 60 mM potassium glutamate, and 2 mM dithiothreitol and is pH-corrected to 7.7 with acetic acid. After the final centrifugation, the wet cell mass was determined, and cells were resuspended in 1 mL of S30A buffer per 1 g of wet cell mass. The cellular resuspension was divided into 1 mL aliquots. Cells were lysed using a Q125 Sonicator (Qsonica, Newton, CT) at a frequency of 20 kHz and at 50% of amplitude. Cells were sonicated on ice with three cycles of 10 seconds on, 10 seconds off, delivering approximately 300 J, at which point the cells appeared visibly lysed. An additional 4 mM of dithiothreitol was added to each tube, and the sonicated mixture was then centrifuged at 12,000 rcf and 4°C for 10 minutes. The supernatant was removed, divided into 1 mL aliquots, and incubated at 37˚C and 220 rpm for 80 minutes. After this runoff reaction, the cellular lysate was centrifuged at 12,000 rcf and 4˚C for 10 minutes. The supernatant was removed and loaded into a 10 kDa MWCO dialysis cassette (Thermo Fisher Scientific). Lysate was dialyzed in 1 L of S30B buffer (14 mM magnesium glutamate, 60 mM potassium glutamate, 1 mM dithiothreitol, pH-corrected to 8.2 with Tris) at 4˚C for 3 hours. Dialyzed lysate was removed and centrifuged at 12,000 rcf and 4˚C for 10 minutes. The supernatant was removed, aliquoted, and stored at -80˚C for future use.

*Cell-free reactions*

Lysate-based cell-free reactions for all experiments were run as previously described^24^. Each cell-free reaction contained 0.85 mM each of GTP, UTP, and CTP, in addition to 1.2 mM ATP, 34 μg/mL of folinic acid, 170 μg/mL *E. coli* tRNA mixture, 130 mM potassium glutamate, 10 mM ammonium glutamate, 12 mM magnesium glutamate, 2 mM each of the 20 standard amino acids, 0.33 mM nicotine adenine dinucleotide (NAD), 0.27 mM coenzyme-A (CoA), 1.5 mM spermidine, 1 mM putrescine, 4 mM sodium oxalate, 33 mM phosphoenolpyruvate (PEP), 27% cell extract, and CPRG at 0.6 mg/mL. Plasmid and pre-expressed LacZω or LacZ_1-954_ were added at the concentrations specified for each experiment.

###### *Calculating ABCs*

Metrics for comparing output curves were calculated as previously described.^12^ Briefly, ABC (Area Between Curves) was used as a quantitative metric to compare the magnitude and speed of response between on and off states for reactions using LacZ reporters. ABC is calculated by determining the area between the absorbance curve with and without expression of the smaller split LacZ variant (*e.g.,* LacZα or LacZ_955-1025_). This enables one-dimensionalization of both the leak and activation of circuits during a reaction. In general, the greater the ABC, the better the split LacZ functionality. Greater ABC indicates a greater difference in visual sensor color over time between on and off conditions.

###### *Protein purification*

For the expression and purification of mCherry used in the protein sensor, plasmids expressing 6×His-tagged proteins under pBAD regulation were transformed into BL21 ΔlacIZYA cells. Single colonies were then grown overnight in 50 ml of 2xYTP medium and tetracycline (15 μg/mL) at 37°C and 220 rpm. The next day, 5 mL of the overnight culture was diluted in 500 mL of 2xYTP medium with tetracycline and incubated at 37°C and 220 rpm in a 1-liter baffled flask. Once the OD reached 0.4 to 0.6, 2 mM arabinose was added to the culture to induce protein expression. Flasks were then transferred to a separate incubator and grown overnight at 25°C and 180 rpm. The next day, cultures were transferred to 50 mL tubes and centrifuged at 2700*g* and 4°C for 15 min. Cells were washed in 1× PBS and centrifuged again under the same conditions. The supernatant was discarded, and cells were resuspended in 2 ml of lysis buffer (50 mM disodium phosphate, 500 mM sodium chloride, 10 mM imidazole, pH 8) per 1 g of wet cell mass. Cells were lysed via sonication using the conditions specified for cell-free lysate preparation except without the addition of dithiothreitol. Lysed cells were centrifuged at 12,000*g* and 4°C for 15 min. Lysates were loaded onto a pre-equilibrated Ni-NTA column and washed with 20 column volumes (CVs) of binding buffer. Each protein was eluted with 10 CVs of elution buffer and then concentrated by spin filter to <1 mL. Proteins were further purified by size exclusion chromatography. Fractions containing high concentrations of protein were collected and combined. Proteins were buffer-exchanged into S30B buffer. Protein purity was assessed via SDS-PAGE. Protein concentration was determined by absorbance at 280 nm.

*Data analysis*

All reactions were performed in triplicate and error was propagated through the calculation and plotted according to standard error propagation calculations. For Figures 1C and S4, triplicate values were fitted with a Hill 1 equation (a modified hill equation with offset, equation shown below) using the built-in function in Origin (OriginLab). Statistics in Figure 2B were calculated using a two-sample t-test.

$$y=min\_value+(max\_value-min\_value)\frac{x^{n}}{k^{n}+x^{n}}$$

#### Supplementary data

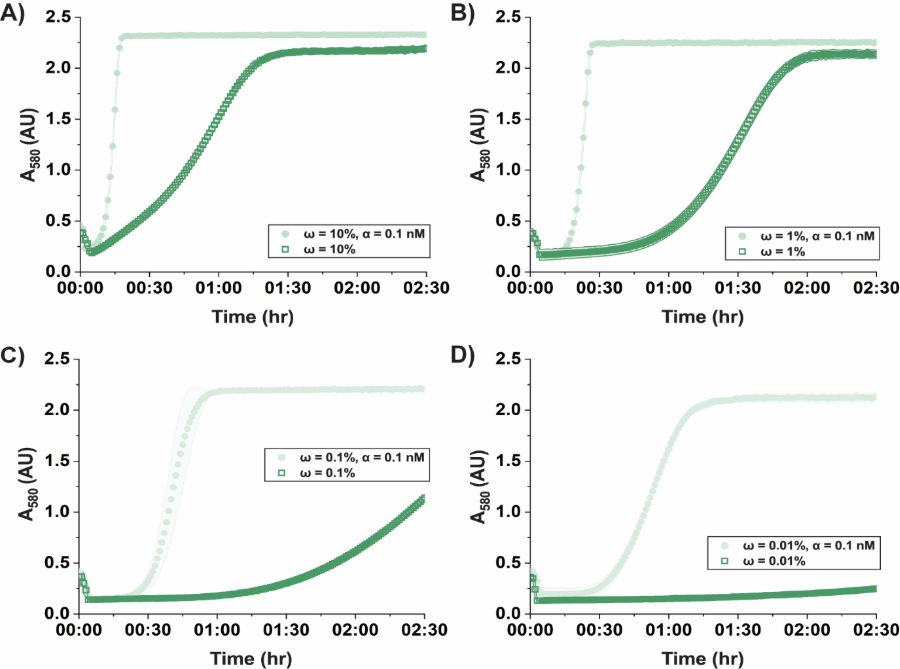

Figure S1: Characterization of leak and activation of the conventional split LacZ system in a PURE cell-free expression system. (A-D) Leak, which is the activity of pre-expressed LacZω in the absence of LacZα, is shown in dark green. Activation, which is the activity of pre-expressed LacZω in the presence of LacZα, is shown in light green. Panels represent different dilutions of pre-expressed LacZω; the percentages indicate the volume percentage of a PURE pre-expression reaction present in the final PURE colorimetric reaction. Each panel has the same concentration of LacZα plasmid DNA added to the reaction. Dots and shaded regions represent the arithmetic mean ± SD of *n* = 3 technical replicates.

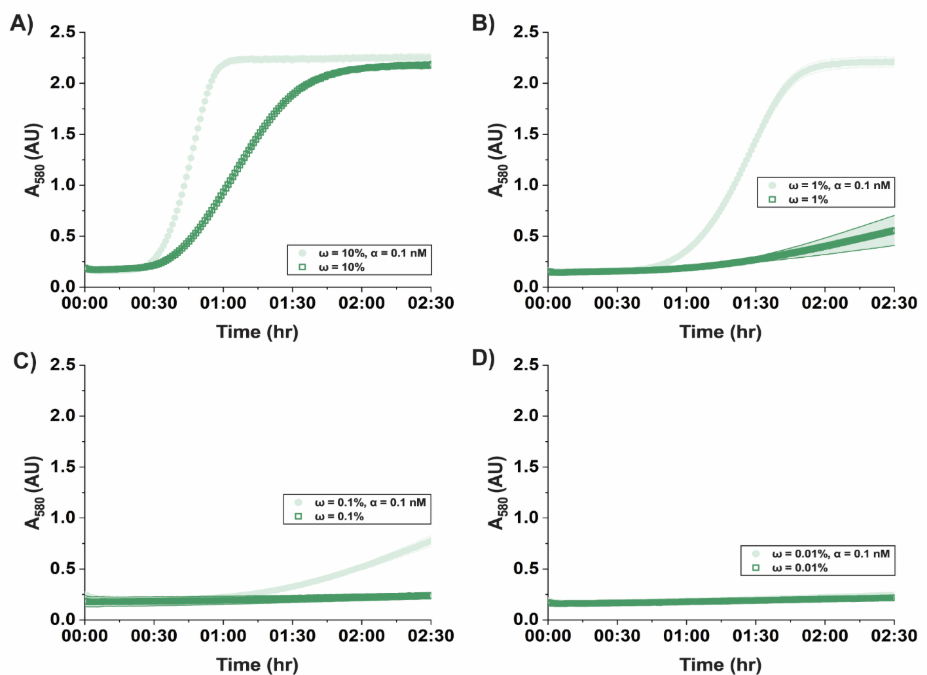

**Figure S2. Characterization of leak and activation of the conventional split LacZ system in a crude lysate-based cell-free expression system. (A-D) Leak, which is the activity of pre-expressed LacZω in the absence of LacZα, is shown in dark green. Activation, which is the activity of pre-expressed LacZω in the presence of LacZα, is shown in light green. Panels represent different dilutions of pre-expressed LacZω; the percentages indicate the volume percentage of a crude lysate-based pre-expression reaction present in the final crude lysate-based colorimetric reaction. Each panel has the same concentration of LacZα plasmid DNA added to the reaction. Dots and shaded regions represent the arithmetic mean ± SD of *n* = 3 technical replicates.**

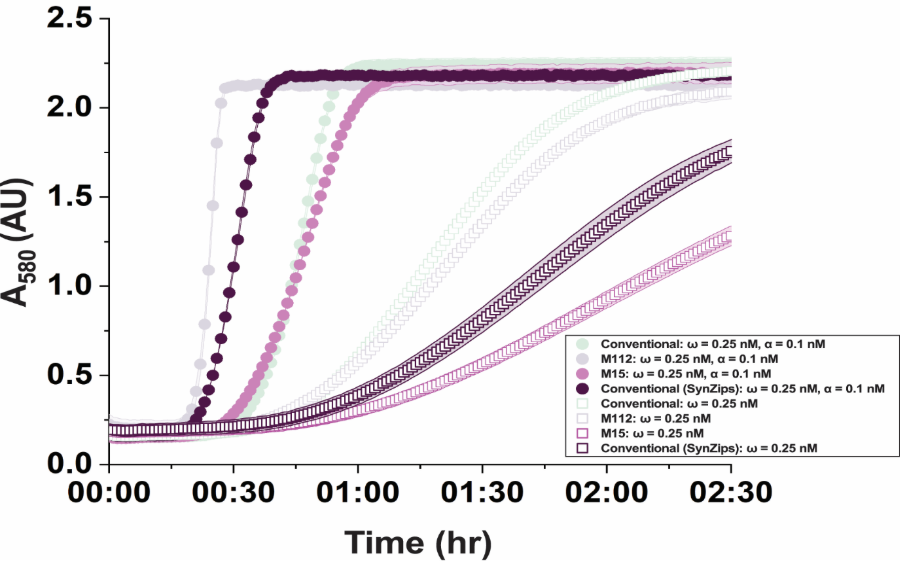

Figure S3. Comparison of activation and leak of established split LacZ variants to the conventional system in lysate-based cell-free reactions. Also included is the addition of SYNZIPs to the conventional split enzyme. Dots and shaded regions represent the arithmetic mean ± SD of *n* = 3 technical replicates.

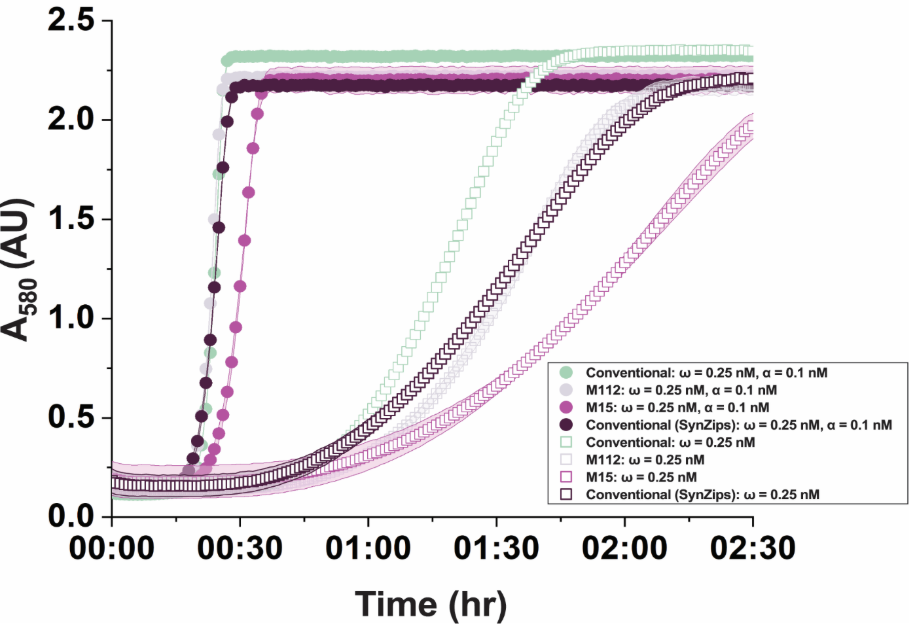

Figure S4. Comparison of activation and leak of established split LacZ variants to the conventional system in PURE cell-free reactions. Also included is the addition of SYNZIPs to the conventional split enzyme. Dots and shaded regions represent the arithmetic mean ± SD of *n* = 3 technical replicates.

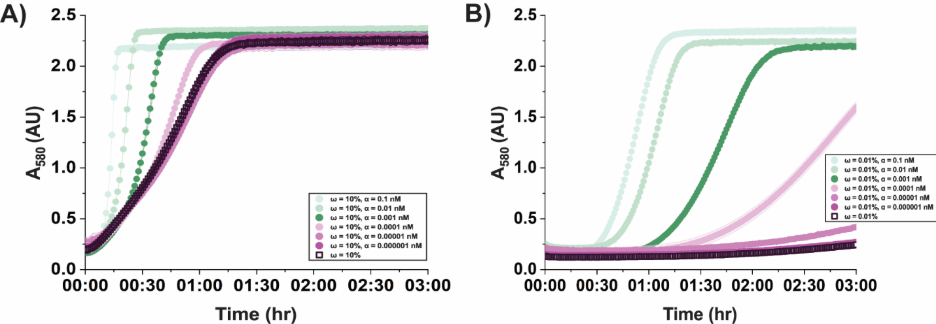

Figure S5. Raw data for Figure 1C. Output for the conventional Split LacZ system was measured at two different LacZω concentrations over a range of LacZα DNA concentrations in a PURE system. (A) 10% pre-expressed LacZω; (B) 1% pre-expressed LacZω. Dots and shaded regions represent the arithmetic mean ± SD of *n* = 3 technical replicates.

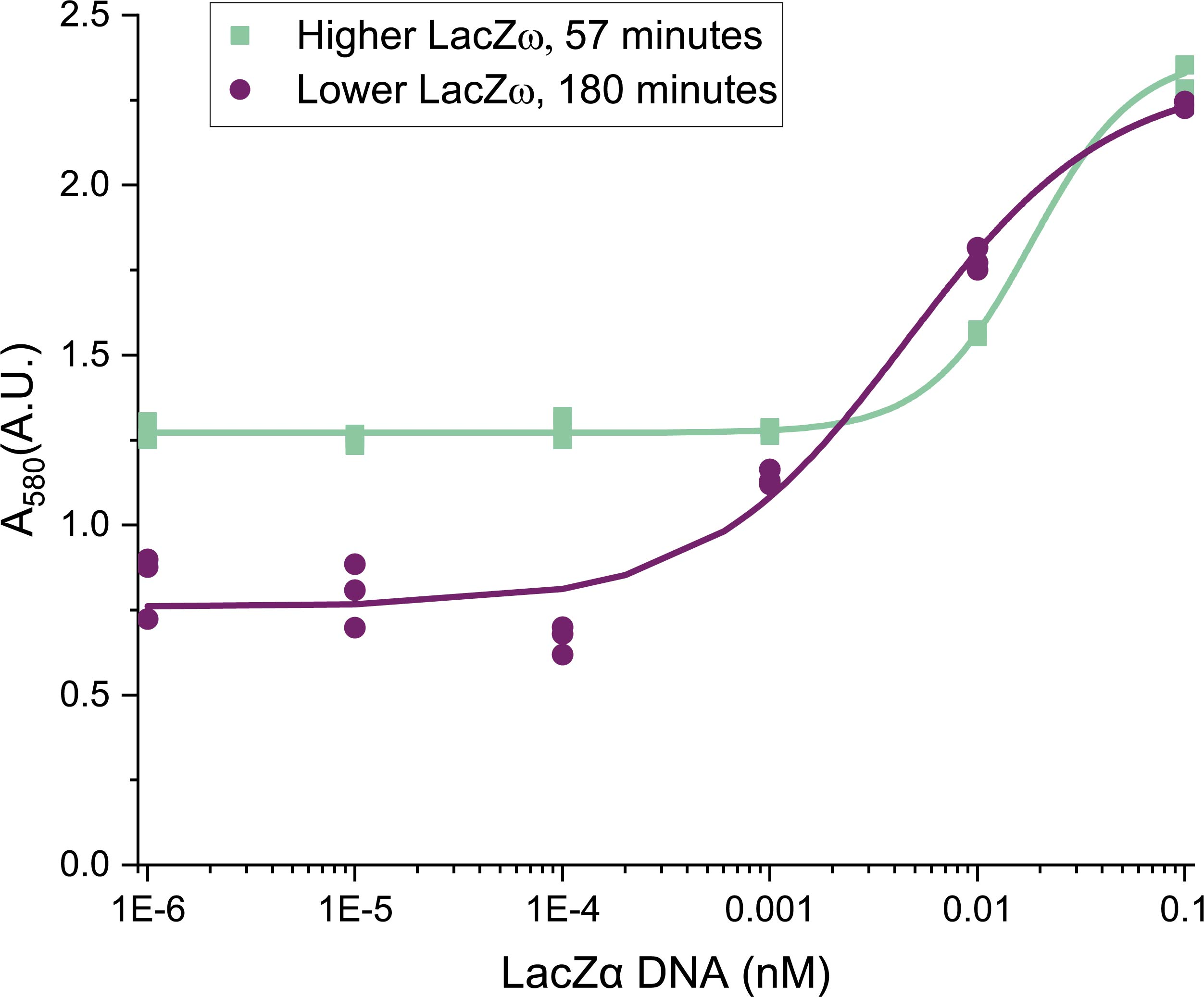

Figure S6. Output at maximum dynamic range for two different LacZω concentrations in a lysate-based cell-free reaction. Absorbance readings over a range of LacZα DNA concentrations are shown at two different pre-expressed LacZω concentrations (10% and 1% dilution). Absorbance at 580 nm describes the conversion of yellow CPRG to purple CPR. Data for each LacZω concentration is for a single time point (57 minutes for high LacZω; 180 minutes for low LacZω) that maximizes across all tested LacZα concentrations the difference between the signal with and without LacZα. Lines represent the fitted Hill 1 equation. Dots represent data for *n* = 3 technical replicates. See methods for detailed description of all calculations.

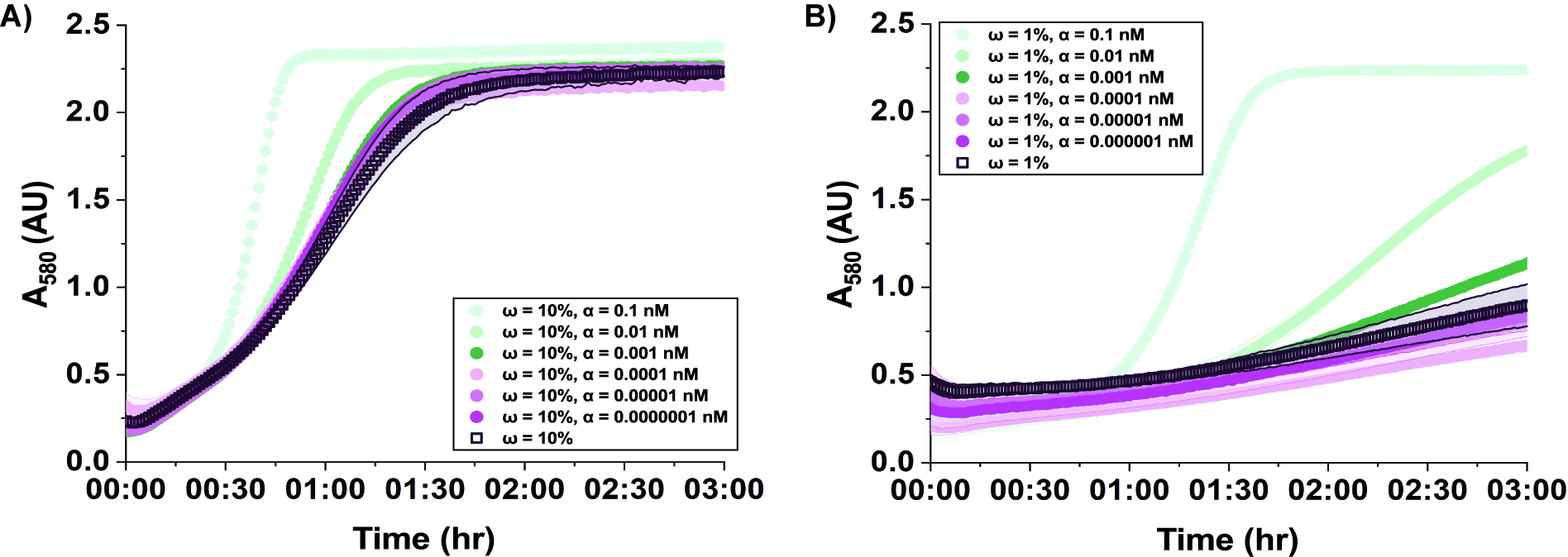

Figure S7. Raw data for Figure S6. Output for the conventional Split LacZ system was measured at two different LacZω concentrations over a range of LacZα DNA concentrations in a lysate-based cell-free system. (A) 10% pre-expressed LacZω; (B) 1% pre-expressed LacZω. Dots and shaded regions represent the arithmetic mean ± SD  of *n* = 3 technical replicates.

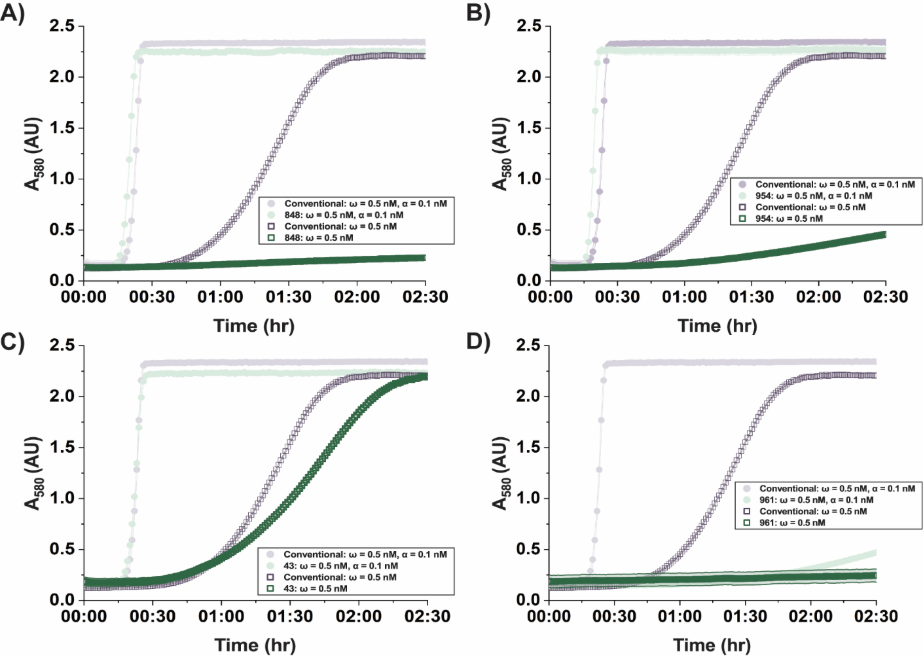

Figure S8. Raw data for ABCs shown in Figure 2A in a PURE system. Absorbance readings show activation and leak of different novel split LacZ variants (green) compared to the conventional split system (purple). Split fragments are labeled according to the LacZ residue number just before the protein split. LacZω plasmid DNA was added at 0.5 nM and LacZα plasmid DNA was added at 0.1 nM.  Dots and shaded regions represent the arithmetic mean ± SD of *n* = 3 technical replicates.

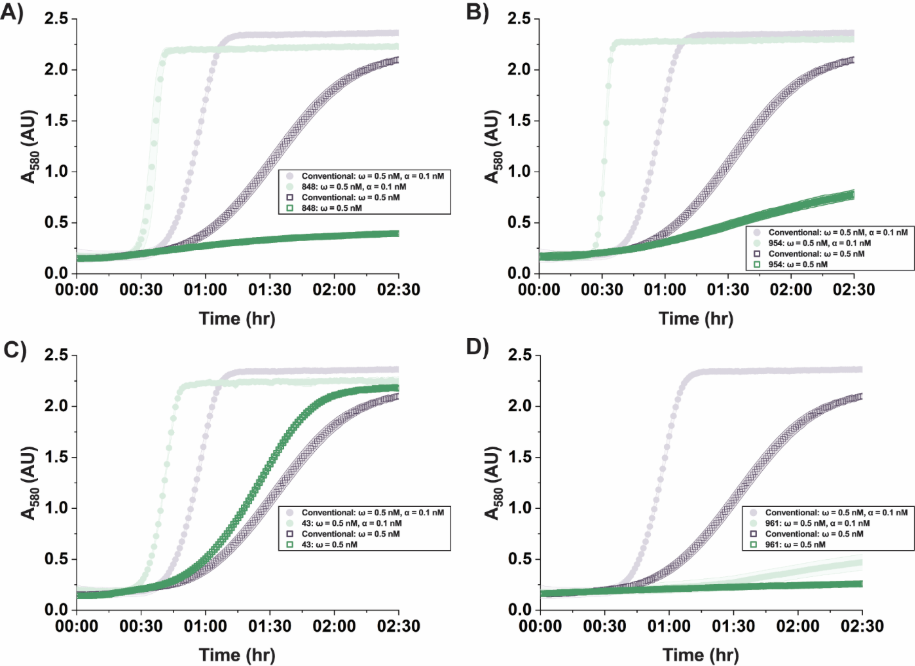

Figure S9. Raw data for ABCs shown in Figure 2A in a lysate-based system. Absorbance readings show activation and leak of different novel split LacZ variants (green) compared to the conventional split system (purple). Split fragments are labeled according to the LacZ residue number just before the protein split. LacZω DNA was added at 0.5 nM and LacZα DNA was added at 0.1 nM. Dots and shaded regions represent the arithmetic mean ± SD of *n* = 3 technical replicates.

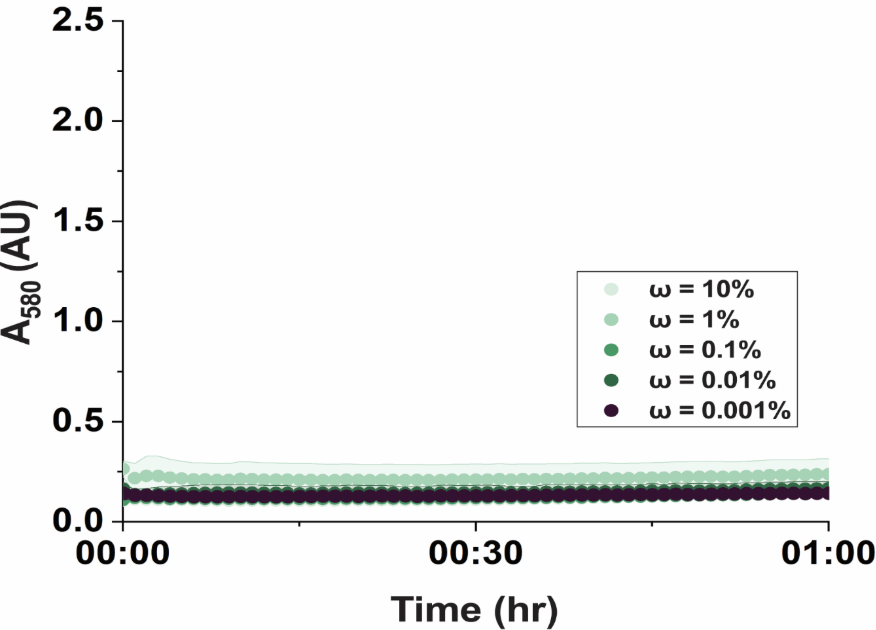

Figure S10: Analysis of leak at different concentrations of pre-expressed LacZ_1-954_ in a PURE system. Percentages represent the volume fraction of a LacZ_1-954_ pre-expression reaction in the final reaction. There is negligible leak at any concentration of LacZ_1-954_ during the first hour of reaction. Dots and shaded regions represent the arithmetic mean ± SD of n = 3 technical replicates.

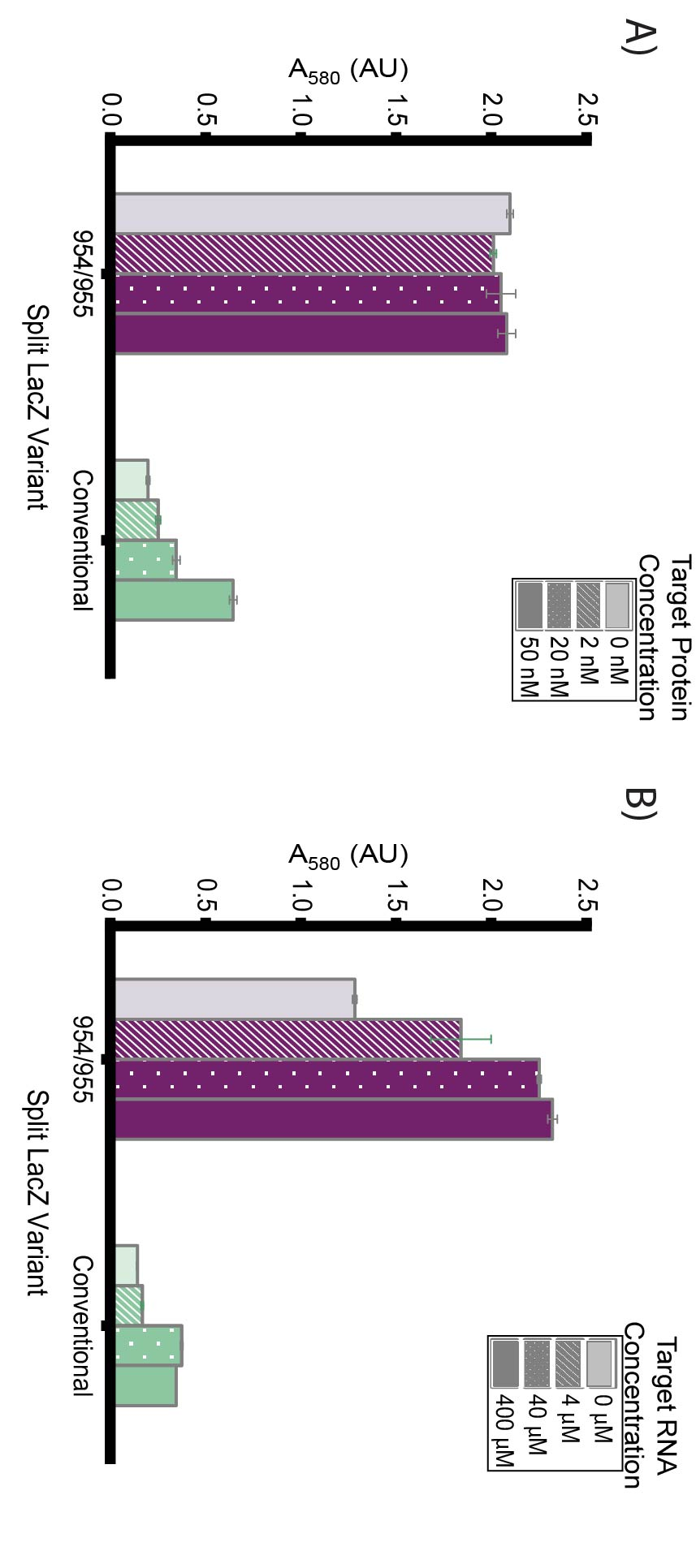

**Figure S11.** **Protein and RNA detection after a 40-minute incubation. Data corresponding to Figure 3 but at a later time point. (A) Protein sensor absorbance readings at different protein concentrations after 40-minute incubation. At this time, different protein concentrations are not distinguishable for the AA954 system because signal saturation has already occurred, and leaky signal due to the protein-sensing mechanism (not the LacZ reporter) has also saturated the signal. (B) RNA sensor absorbance readings at different RNA concentrations after 40-minute incubation. Leaky signal due to the RNA-sensing mechanism is less prominent than in panel A. Bars and error bars represent the arithmetic mean ± SD of *n* = 3 technical replicates.**

**Amino acid sequences for alternative split LacZ**

In all cases, (N) represents the N-terminal LacZ fragment and (C) is the C-terminal LacZ fragment. Synzips are shown in green where applicable.

| **Split Name** | **Amino Acid Sequence** |
| --- | --- |
| (N) Conventional - α | MTMITDSLAVVLQRRDWENPGVTQLNRLAAHPPFASWRNSEEARTDRPSQQLRSLNGEW* |
| (C) Conventional - ω | MTMITDSLAVARTDRPSQQLRSLNGEWRFAWFPAPEAVPESWLECDLPEADTVVVPSNWQMHGYDAPIYTNVTYPITVNPPFVPTENPTGCYSLTFNVDESWLQEGQTRIIFDGVNSAFHLWCNGRWVGYGQDSRLPSEFDLSAFLRAGENRLAVMVLRWSDGSYLEDQDMWRMSGIFRDVSLLHKPTTQISDFHVATRFNDDFSRAVLEAEVQMCGELRDYLRVTVSLWQGETQVASGTAPFGGEIIDERGGYADRVTLRLNVENPKLWSAEIPNLYRAVVELHTADGTLIEAEACDVGFREVRIENGLLLLNGKPLLIRGVNRHEHHPLHGQVMDEQTMVQDILLMKQNNFNAVRCSHYPNHPLWYTLCDRYGLYVVDEANIETHGMVPMNRLTDDPRWLPAMSERVTRMVQRDRNHPSVIIWSLGNESGHGANHDALYRWIKSVDPSRPVQYEGGGADTTATDIICPMYARVDEDQPFPAVPKWSIKKWLSLPGETRPLILCEYAHAMGNSLGGFAKYWQAFRQYPRLQGGFVWDWVDQSLIKYDENGNPWSAYGGDFGDTPNDRQFCMNGLVFADRTPHPALTEAKHQQQFFQFRLSGQTIEVTSEYLFRHSDNELLHWMVALDGKPLASGEVPLDVAPQGKQLIELPELPQPESAGQLWLTVRVVQPNATAWSEAGHISAWQQWRLAENLSVTLPAASHAIPHLTTSEMDFCIELGNKRWQFNRQSGFLSQMWIGDKKQLLTPLRDQFTRAPLDNDIGVSEATRIDPNAWVERWKAAGHYQAEAALLQCTADTLADAVLITTAHAWQHQGKTLFISRKTYRIDGSGQMAITVDVEVASDTPHPARIGLNCQLAQVAERVNWLGLGPQENYPDRLTAACFDRWDLPLSDMYTPYVFPSENGLRCGTRELNYGPHQWRGDFQFNISRYSQQQLMETSHRHLLHAEEGTWLNIDGFHMGIGGDDSWSPSVSAEFQLSAGRYHYQLVWCQK* |
| (N) Conventional (SynZip) - α | MTMITDSLAVVLQRRDWENPGVTQLNRLAAHPPFASWRNSEEARTDRPSQQLRSLNGEWGGSGGGSNEKEELKSKKAELRNRIEQLKQKREQLKQKIANLRKEIEAYK* |
| (C) Conventional (SynZip) - ω | MSIAATLENDLARLENENARLEKDIANLERDLAKLEREEAYFGGSGGTMITDSLAVARTDRPSQQLRSLNGEWRFAWFPAPEAVPESWLECDLPEADTVVVPSNWQMHGYDAPIYTNVTYPITVNPPFVPTENPTGCYSLTFNVDESWLQEGQTRIIFDGVNSAFHLWCNGRWVGYGQDSRLPSEFDLSAFLRAGENRLAVMVLRWSDGSYLEDQDMWRMSGIFRDVSLLHKPTTQISDFHVATRFNDDFSRAVLEAEVQMCGELRDYLRVTVSLWQGETQVASGTAPFGGEIIDERGGYADRVTLRLNVENPKLWSAEIPNLYRAVVELHTADGTLIEAEACDVGFREVRIENGLLLLNGKPLLIRGVNRHEHHPLHGQVMDEQTMVQDILLMKQNNFNAVRCSHYPNHPLWYTLCDRYGLYVVDEANIETHGMVPMNRLTDDPRWLPAMSERVTRMVQRDRNHPSVIIWSLGNESGHGANHDALYRWIKSVDPSRPVQYEGGGADTTATDIICPMYARVDEDQPFPAVPKWSIKKWLSLPGETRPLILCEYAHAMGNSLGGFAKYWQAFRQYPRLQGGFVWDWVDQSLIKYDENGNPWSAYGGDFGDTPNDRQFCMNGLVFADRTPHPALTEAKHQQQFFQFRLSGQTIEVTSEYLFRHSDNELLHWMVALDGKPLASGEVPLDVAPQGKQLIELPELPQPESAGQLWLTVRVVQPNATAWSEAGHISAWQQWRLAENLSVTLPAASHAIPHLTTSEMDFCIELGNKRWQFNRQSGFLSQMWIGDKKQLLTPLRDQFTRAPLDNDIGVSEATRIDPNAWVERWKAAGHYQAEAALLQCTADTLADAVLITTAHAWQHQGKTLFISRKTYRIDGSGQMAITVDVEVASDTPHPARIGLNCQLAQVAERVNWLGLGPQENYPDRLTAACFDRWDLPLSDMYTPYVFPSENGLRCGTRELNYGPHQWRGDFQFNISRYSQQQLMETSHRHLLHAEEGTWLNIDGFHMGIGGDDSWSPSVSAEFQLSAGRYHYQLVWCQK* |
| (N) LacZ_1-954_ | MSIAATLENDLARLENENARLEKDIANLERDLAKLEREEAYFGGSGGDFQFNISRYSQQQLMETSHRHLLHAEEGTWLNIDGFHMGIGGDDSWSPSVSAEFQLSAGRYHYQLVWCQK*VDRLLTKPERKLSWLLPPLSN |
| (C) LacZ_955-1025_ | MTMITDSLAVVLQRRDWENPGVTQLNRLAAHPPFASWRNSEEARTDRPSQQLRSLNGEWRFAWFPAPEAVPESWLECDLPEADTVVVPSNWQMHGYDAPIYTNVTYPITVNPPFVPTENPTGCYSLTFNVDESWLQEGQTRIIFDGVNSAFHLWCNGRWVGYGQDSRLPSEFDLSAFLRAGENRLAVMVLRWSDGSYLEDQDMWRMSGIFRDVSLLHKPTTQISDFHVATRFNDDFSRAVLEAEVQMCGELRDYLRVTVSLWQGETQVASGTAPFGGEIIDERGGYADRVTLRLNVENPKLWSAEIPNLYRAVVELHTADGTLIEAEACDVGFREVRIENGLLLLNGKPLLIRGVNRHEHHPLHGQVMDEQTMVQDILLMKQNNFNAVRCSHYPNHPLWYTLCDRYGLYVVDEANIETHGMVPMNRLTDDPRWLPAMSERVTRMVQRDRNHPSVIIWSLGNESGHGANHDALYRWIKSVDPSRPVQYEGGGADTTATDIICPMYARVDEDQPFPAVPKWSIKKWLSLPGETRPLILCEYAHAMGNSLGGFAKYWQAFRQYPRLQGGFVWDWVDQSLIKYDENGNPWSAYGGDFGDTPNDRQFCMNGLVFADRTPHPALTEAKHQQQFFQFRLSGQTIEVTSEYLFRHSDNELLHWMVALDGKPLASGEVPLDVAPQGKQLIELPELPQPESAGQLWLTVRVVQPNATAWSEAGHISAWQQWRLAENLSVTLPAASHAIPHLTTSEMDFCIELGNKRWQFNRQSGFLSQMWIGDKKQLLTPLRDQFTRAPLDNDIGVSEATRIDPNAWVERWKAAGHYQAEAALLQCTADTLADAVLITTAHAWQHQGKTLFISRKTYRIDGSGQMAITVDVEVASDTPHPARIGLNCQLAQVAERVNWLGLGPQENYPDRLTAACFDRWDLPLSDMYTPYVFPSENGLRCGTRELNYGPHQWRGGGSGGGSNEKEELKSKKAELRNRIEQLKQKREQLKQKIANLRKEIEAYK* |
| (N) LacZ_1-43_ | MTMITDSLAVVLQRRDWENPGVTQLNRLAAHPPFASWRNSEEAGGSGGGSNEKEELKSKKAELRNRIEQLKQKREQLKQKIANLRKEIEAYK* |
| (C) LacZ_44-1025_ | MSIAATLENDLARLENENARLEKDIANLERDLAKLEREEAYFGGSGGRTDRPSQQLRSLNGEWRFAWFPAPEAVPESWLECDLPEADTVVVPSNWQMHGYDAPIYTNVTYPITVNPPFVPTENPTGCYSLTFNVDESWLQEGQTRIIFDGVNSAFHLWCNGRWVGYGQDSRLPSEFDLSAFLRAGENRLAVMVLRWSDGSYLEDQDMWRMSGIFRDVSLLHKPTTQISDFHVATRFNDDFSRAVLEAEVQMCGELRDYLRVTVSLWQGETQVASGTAPFGGEIIDERGGYADRVTLRLNVENPKLWSAEIPNLYRAVVELHTADGTLIEAEACDVGFREVRIENGLLLLNGKPLLIRGVNRHEHHPLHGQVMDEQTMVQDILLMKQNNFNAVRCSHYPNHPLWYTLCDRYGLYVVDEANIETHGMVPMNRLTDDPRWLPAMSERVTRMVQRDRNHPSVIIWSLGNESGHGANHDALYRWIKSVDPSRPVQYEGGGADTTATDIICPMYARVDEDQPFPAVPKWSIKKWLSLPGETRPLILCEYAHAMGNSLGGFAKYWQAFRQYPRLQGGFVWDWVDQSLIKYDENGNPWSAYGGDFGDTPNDRQFCMNGLVFADRTPHPALTEAKHQQQFFQFRLSGQTIEVTSEYLFRHSDNELLHWMVALDGKPLASGEVPLDVAPQGKQLIELPELPQPESAGQLWLTVRVVQPNATAWSEAGHISAWQQWRLAENLSVTLPAASHAIPHLTTSEMDFCIELGNKRWQFNRQSGFLSQMWIGDKKQLLTPLRDQFTRAPLDNDIGVSEATRIDPNAWVERWKAAGHYQAEAALLQCTADTLADAVLITTAHAWQHQGKTLFISRKTYRIDGSGQMAITVDVEVASDTPHPARIGLNCQLAQVAERVNWLGLGPQENYPDRLTAACFDRWDLPLSDMYTPYVFPSENGLRCGTRELNYGPHQWRGDFQFNISRYSQQQLMETSHRHLLHAEEGTWLNIDGFHMGIGGDDSWSPSVSAEFQLSAGRYHYQLVWCQK* |
| (N) LacZ_1-848_ | MTMITDSLAVVLQRRDWENPGVTQLNRLAAHPPFASWRNSEEARTDRPSQQLRSLNGEWRFAWFPAPEAVPESWLECDLPEADTVVVPSNWQMHGYDAPIYTNVTYPITVNPPFVPTENPTGCYSLTFNVDESWLQEGQTRIIFDGVNSAFHLWCNGRWVGYGQDSRLPSEFDLSAFLRAGENRLAVMVLRWSDGSYLEDQDMWRMSGIFRDVSLLHKPTTQISDFHVATRFNDDFSRAVLEAEVQMCGELRDYLRVTVSLWQGETQVASGTAPFGGEIIDERGGYADRVTLRLNVENPKLWSAEIPNLYRAVVELHTADGTLIEAEACDVGFREVRIENGLLLLNGKPLLIRGVNRHEHHPLHGQVMDEQTMVQDILLMKQNNFNAVRCSHYPNHPLWYTLCDRYGLYVVDEANIETHGMVPMNRLTDDPRWLPAMSERVTRMVQRDRNHPSVIIWSLGNESGHGANHDALYRWIKSVDPSRPVQYEGGGADTTATDIICPMYARVDEDQPFPAVPKWSIKKWLSLPGETRPLILCEYAHAMGNSLGGFAKYWQAFRQYPRLQGGFVWDWVDQSLIKYDENGNPWSAYGGDFGDTPNDRQFCMNGLVFADRTPHPALTEAKHQQQFFQFRLSGQTIEVTSEYLFRHSDNELLHWMVALDGKPLASGEVPLDVAPQGKQLIELPELPQPESAGQLWLTVRVVQPNATAWSEAGHISAWQQWRLAENLSVTLPAASHAIPHLTTSEMDFCIELGNKRWQFNRQSGFLSQMWIGDKKQLLTPLRDQFTRAPLDNDIGVSEATRIDPNAWVERWKAAGHYQAEAALLQCTADTLADAVLITTAHAWQHQGGSGGGSNEKEELKSKKAELRNRIEQLKQKREQLKQKIANLRKEIEAYK* |
| (C) LacZ_849-1025_ | MSIAATLENDLARLENENARLEKDIANLERDLAKLEREEAYFGGSGGGKTLFISRKTYRIDGSGQMAITVDVEVASDTPHPARIGLNCQLAQVAERVNWLGLGPQENYPDRLTAACFDRWDLPLSDMYTPYVFPSENGLRCGTRELNYGPHQWRGDFQFNISRYSQQQLMETSHRHLLHAEEGTWLNIDGFHMGIGGDDSWSPSVSAEFQLSAGRYHYQLVWCQK* |
| (N) LacZ_1-961_ | MTMITDSLAVVLQRRDWENPGVTQLNRLAAHPPFASWRNSEEARTDRPSQQLRSLNGEWRFAWFPAPEAVPESWLECDLPEADTVVVPSNWQMHGYDAPIYTNVTYPITVNPPFVPTENPTGCYSLTFNVDESWLQEGQTRIIFDGVNSAFHLWCNGRWVGYGQDSRLPSEFDLSAFLRAGENRLAVMVLRWSDGSYLEDQDMWRMSGIFRDVSLLHKPTTQISDFHVATRFNDDFSRAVLEAEVQMCGELRDYLRVTVSLWQGETQVASGTAPFGGEIIDERGGYADRVTLRLNVENPKLWSAEIPNLYRAVVELHTADGTLIEAEACDVGFREVRIENGLLLLNGKPLLIRGVNRHEHHPLHGQVMDEQTMVQDILLMKQNNFNAVRCSHYPNHPLWYTLCDRYGLYVVDEANIETHGMVPMNRLTDDPRWLPAMSERVTRMVQRDRNHPSVIIWSLGNESGHGANHDALYRWIKSVDPSRPVQYEGGGADTTATDIICPMYARVDEDQPFPAVPKWSIKKWLSLPGETRPLILCEYAHAMGNSLGGFAKYWQAFRQYPRLQGGFVWDWVDQSLIKYDENGNPWSAYGGDFGDTPNDRQFCMNGLVFADRTPHPALTEAKHQQQFFQFRLSGQTIEVTSEYLFRHSDNELLHWMVALDGKPLASGEVPLDVAPQGKQLIELPELPQPESAGQLWLTVRVVQPNATAWSEAGHISAWQQWRLAENLSVTLPAASHAIPHLTTSEMDFCIELGNKRWQFNRQSGFLSQMWIGDKKQLLTPLRDQFTRAPLDNDIGVSEATRIDPNAWVERWKAAGHYQAEAALLQCTADTLADAVLITTAHAWQHQGKTLFISRKTYRIDGSGQMAITVDVEVASDTPHPARIGLNCQLAQVAERVNWLGLGPQENYPDRLTAACFDRWDLPLSDMYTPYVFPSENGLRCGTRELNYGPHQWRGDFQFNISGGSGGGSNEKEELKSKKAELRNRIEQLKQKREQLKQKIANLRKEIEAYK* |
| (C) LacZ_962-1025_ | MSIAATLENDLARLENENARLEKDIANLERDLAKLEREEAYFGGSGGRYSQQQLMETSHRHLLHAEEGTWLNIDGFHMGIGGDDSWSPSVSAEFQLSAGRYHYQLVWCQK* |
| (N) M112 - ω | MTMITDSLAVVLQRRDWENPGVTPFASWRNSEEARTDRPSQQLRSLNGEWRFAWFPAPEAVPESWLECDLPEADTVVVPSNWQMHGYDAPIYTNVTYPITVNPPFVPTENPTGCYSLTFNVDESWLQEGQTRIIFDGVNSAFHLWCNGRWVGYGQDSRLPSEFDLSAFLRAGENRLAVMVLRWSDGSYLEDQDMWRMSGIFRDVSLLHKPTTQISDFHVATRFNDDFSRAVLEAEVQMCGELRDYLRVTVSLWQGETQVASGTAPFGGEIIDERGGYADRVTLRLNVENPKLWSAEIPNLYRAVVELHTADGTLIEAEACDVGFREVRIENGLLLLNGKPLLIRGVNRHEHHPLHGQVMDEQTMVQDILLMKQNNFNAVRCSHYPNHPLWYTLCDRYGLYVVDEANIETHGMVPMNRLTDDPRWLPAMSERVTRMVQRDRNHPSVIIWSLGNESGHGANHDALYRWIKSVDPSRPVQYEGGGADTTATDIICPMYARVDEDQPFPAVPKWSIKKWLSLPGETRPLILCEYAHAMGNSLGGFAKYWQAFRQYPRLQGGFVWDWVDQSLIKYDENGNPWSAYGGDFGDTPNDRQFCMNGLVFADRTPHPALTEAKHQQQFFQFRLSGQTIEVTSEYLFRHSDNELLHWMVALDGKPLASGEVPLDVAPQGKQLIELPELPQPESAGQLWLTVRVVQPNATAWSEAGHISAWQQWRLAENLSVTLPAASHAIPHLTTSEMDFCIELGNKRWQFNRQSGFLSQMWIGDKKQLLTPLRDQFTRAPLDNDIGVSEATRIDPNAWVERWKAAGHYQAEAALLQCTADTLADAVLITTAHAWQHQGKTLFISRKTYRIDGSGQMAITVDVEVASDTPHPARIGLNCQLAQVAERVNWLGLGPQENYPDRLTAACFDRWDLPLSDMYTPYVFPSENGLRCGTRELNYGPHQWRGDFQFNISRYSQQQLMETSHRHLLHAEEGTWLNIDGFHMGIGGDDSWSPSVSAEFQLSAGRYHYQLVWCQK* |
| (N) M15 - ω | MTMITDSLAVVARTDRPSQQLRSLNGEWRFAWFPAPEAVPESWLECDLPEADTVVVPSNWQMHGYDAPIYTNVTYPITVNPPFVPTENPTGCYSLTFNVDESWLQEGQTRIIFDGVNSAFHLWCNGRWVGYGQDSRLPSEFDLSAFLRAGENRLAVMVLRWSDGSYLEDQDMWRMSGIFRDVSLLHKPTTQISDFHVATRFNDDFSRAVLEAEVQMCGELRDYLRVTVSLWQGETQVASGTAPFGGEIIDERGGYADRVTLRLNVENPKLWSAEIPNLYRAVVELHTADGTLIEAEACDVGFREVRIENGLLLLNGKPLLIRGVNRHEHHPLHGQVMDEQTMVQDILLMKQNNFNAVRCSHYPNHPLWYTLCDRYGLYVVDEANIETHGMVPMNRLTDDPRWLPAMSERVTRMVQRDRNHPSVIIWSLGNESGHGANHDALYRWIKSVDPSRPVQYEGGGADTTATDIICPMYARVDEDQPFPAVPKWSIKKWLSLPGETRPLILCEYAHAMGNSLGGFAKYWQAFRQYPRLQGGFVWDWVDQSLIKYDENGNPWSAYGGDFGDTPNDRQFCMNGLVFADRTPHPALTEAKHQQQFFQFRLSGQTIEVTSEYLFRHSDNELLHWMVALDGKPLASGEVPLDVAPQGKQLIELPELPQPESAGQLWLTVRVVQPNATAWSEAGHISAWQQWRLAENLSVTLPAASHAIPHLTTSEMDFCIELGNKRWQFNRQSGFLSQMWIGDKKQLLTPLRDQFTRAPLDNDIGVSEATRIDPNAWVERWKAAGHYQAEAALLQCTADTLADAVLITTAHAWQHQGKTLFISRKTYRIDGSGQMAITVDVEVASDTPHPARIGLNCQLAQVAERVNWLGLGPQENYPDRLTAACFDRWDLPLSDMYTPYVFPSENGLRCGTRELNYGPHQWRGDFQFNISRYSQQQLMETSHRHLLHAEEGTWLNIDGFHMGIGGDDSWSPSVSAEFQLSAGRYHYQLVWCQK* |
| (C) M15/M112 - α | MTMITDSLAVVLQRRDWENPGVTQLNRLAAHPPFASWRNSEEARTDRPSQQLRSLNGEWRFAWFPAPEAVPESWLECDLPEADTVVVPSNWQM* |
